# Associating estimated gene expression with neuroimaging phenotypes across people and brain regions with AGENT-P

**DOI:** 10.64898/2026.11.29.770010

**Authors:** Keyi Tang, Nhung Hoang, Neda Sardaripour, John A. Capra, Mika Rubinov

**Author notes:** Equal contribution (Keyi Tang, Nhung Hoang, Mika Rubinov).

## Abstract

Investigations of the genetic basis of neuroimaging phenotypes largely center around genome-wide association studies (GWAS) or transcriptomic analyses. Transcriptome-wide association studies (TWAS) offer a middle ground by linking neuroimaging phenotypes with genetically regulated gene expression. Despite the potential of TWAS, however, these methods remain underused in neuroimaging research, in considerable part due to a fragmented set of methodologies. Here, we increase the accessibility of this approach by developing AGENT-P (Association of Gene Expression to Neural Traits Pipeline), an integrated, comprehensive, and accessible pipeline for TWAS of neuroimaging phenotypes. AGENT-P integrates four popular TWAS methods for eight brain regions and can be readily extended to include additional models and brain regions. It associates estimated gene expression with neural phenotypes by using either individual genotype data or pre-computed GWAS results. It can also combine associations across methods and regions through meta-analysis. To illustrate the use of AGENT-P, we used it to perform a TWAS on regional gray-matter volumes from 39,565 UK Biobank participants, and to enhance three prominent genome-wide association studies spanning 84 brain phenotypes of brain volume, surface area, and thickness. We found that 1) competing TWAS methods showed considerable but incomplete agreement, 2) meta-analyses increased the sensitivity of TWAS over individual associations, and 3) TWAS could find biologically relevant genes that were otherwise undetected by GWAS. Together, AGENT-P helps advance neuroimaging genomics by increasing the accessibility of TWAS to neuroimaging researchers.

## Introduction

Much of neuroscience seeks to understand the molecular basis of large-scale neural phenotypes. Studies in human neuroscience typically approach this question from two complementary perspectives. On the one hand, genome-wide association studies, or GWAS, typically build catalogues of associations between human genotypes and neural phenotypes[1], often across thousands of people in biobanks [2,3]. On the other hand, transcriptomic studies typically build atlases of molecular variation across the brain [4–6], often from deeply phenotyped transcriptomic and other -omic data in small numbers of postmortem brains [7,8].

These distinct analysis streams could, in principle, be integrated through associations of transcriptomic and other -omic phenotypes with neural phenotypes across many people. At present, however, the ideal of such integration is hampered by the lack of large populations with both neural and multiomic data.

Transcriptome-wide association studies, or TWAS, offer a practical solution to this challenge[9]. These studies train models of gene expression on large postmortem tissue samples to non-invasively estimate levels of gene expression from genome data alone [10,11] and then associate these estimates with phenotypes in large human populations.

From the perspective of neuroimaging research, the relationship between GWAS and TWAS resembles the well-known relationship between voxel-based and parcel-based studies[12]. GWAS and voxel-based studies both analyze high-resolution units, single-nucleotide polymorphisms (SNPs) or voxels, respectively. By contrast, TWAS and parcel-based studies both:

1. Integrate signals across the high-resolution units of SNPs or voxels.
2. Provide results at the level of more interpretable units of genes or parcels.
3. Are more robust to the effects of adjacent correlations within genes or parcels (due to linkage disequilibrium [13] or spatial autocorrelation [14]).
4. Require many fewer statistical tests than GWAS or voxel-based analyses.

We and others have recently shown the utility of TWAS for neuroimaging research [15–18]. Despite the evident promise of these analyses, however, TWAS are still underused in neuroimaging genomics. This has created a gap between genomic and transcriptomic studies in neuroimaging research.

Here, we help bridge this gap by developing a comprehensive and accessible TWAS tool for neuroimaging genomics. Our tool:

1. Combines four widely used methods for estimating gene expression from genotype data.
2. Performs TWAS through direct associations of individual genotypes and phenotypes, or indirectly, through analysis of summary results of GWAS.
3. Enhances GWAS with gene-based associations, without the need to estimate genetically regulated gene expression from the often restricted or inaccessible genotypes.

In the rest of the article, we first describe our tool and then show its use by doing genotype-level (direct) and summary-level (indirect) TWAS on structural MRI phenotypes, including from existing GWAS resources. As part of this discussion, we also describe some of the basic concepts of TWAS for the benefit of neuroimaging researchers who may not yet be familiar with this method.

## Results

### AGENT-P: Association of Gene Expression to Neural Traits Pipeline

We developed AGENT-P, a comprehensive and accessible tool in Python for neuroimaging TWAS. The tool integrates major software from computational genetics into a single streamlined, modularized, and user-friendly package. It runs on local computers and high-performance computing clusters. The tool is freely available as a Python package on GitHub and PyPI (agentp.rubinovlab.net/). We also provide an online Google Colab notebook that runs example genotype-level and summary-level TWAS on example data, without the need to install software locally.

The tool comprises three main steps.

1. *Processing and quality control*. AGENT-P standardizes and streamlines the input genotype or GWAS data. Specifically, it excludes SNPs that are not supported by TWAS or that fail standard quality-control filters [19] and removes the effects of standard confounders (Methods)[20].
2. *Estimation of gene expression*. AGENT-P estimates genetically regulated gene expression for genes in specific brain regions of individuals. The software includes four popular gene-expression estimation methods for eight cortical and subcortical brain regions (**Figure 1**). In total, the tool can estimate expression of 20,417 unique genes across the 32 sets of gene expression models.
3. *Association analysis*. For each method, the tool can either directly compute TWAS associations between estimated gene expression data and individual phenotypes (genotype-level TWAS), or it can also indirectly estimate these associations from pre-computed GWAS results (summary-level TWAS)[11]. Results across methods and brain regions can then be combined in a TWAS meta-analysis using the aggregated Cauchy association test[21].

**Figure 1.**
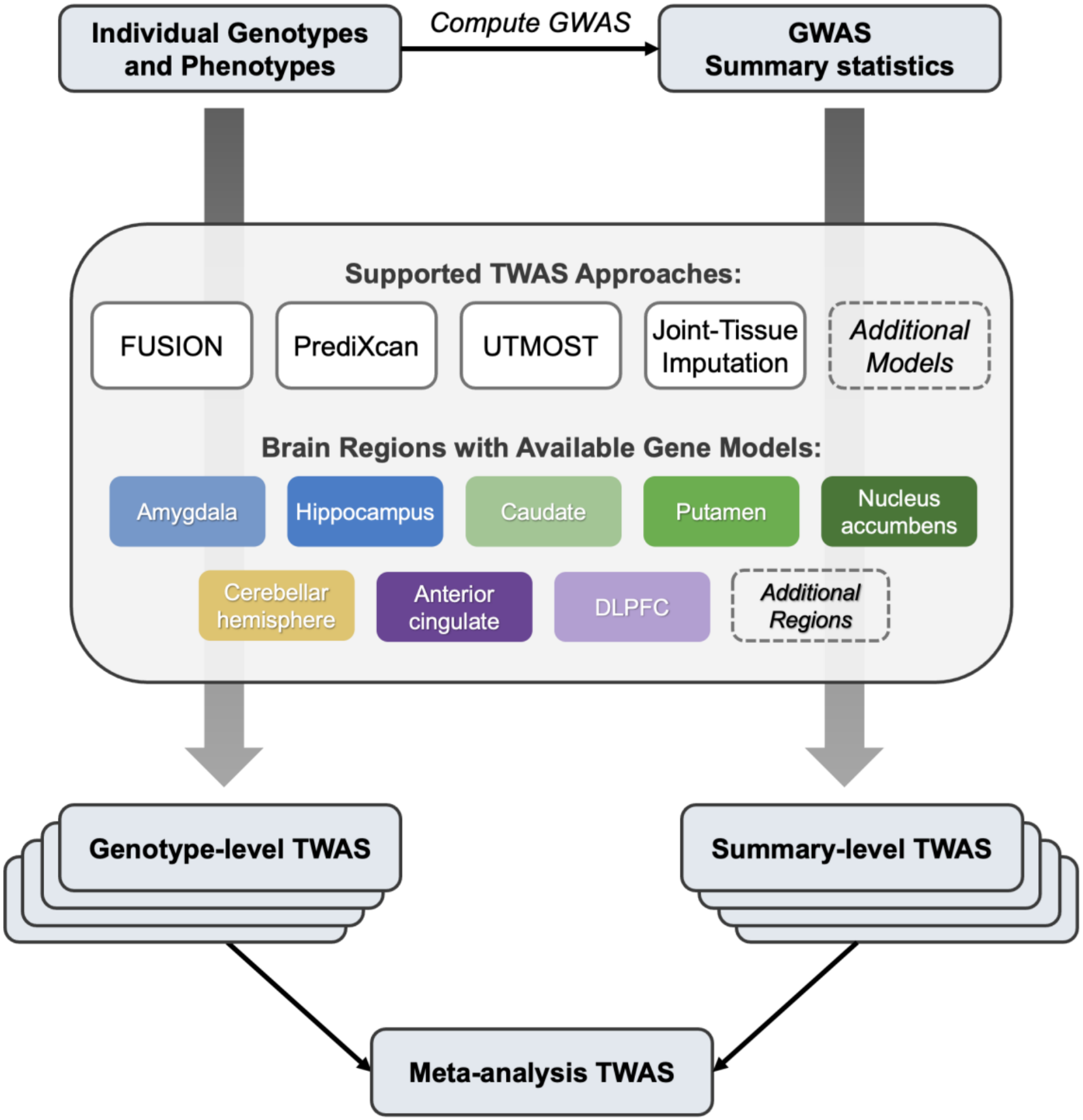
AGENT-P workflow. The AGENT-P workflow accepts individual genotype-phenotype data and/or GWAS summary statistics for the phenotype of interest. It runs genotype-level and summary-level TWAS with 32 sets of gene-expression models (four methods × eight brain regions). It then combines the results across models into a meta-analysis using the aggregated Cauchy association test (ACAT). Its modular design allows the incorporation of additional TWAS approaches and tissue models (dashed boxes).

Together, AGENT-P can compute 64 types of associations for each neural phenotype: 32 model sets (four methods × eight brain regions), each applied at the genotype and summary level. These associations can then be combined into a single meta-analysis association at each level. To be clear, many of these associations will be highly correlated or outright redundant, and in practice investigators need to carefully establish a much smaller number of tests that are most relevant to their questions. Below, we describe the distinct options in detail to help guide these choices. We also compare the performance of these options by doing TWAS of regional brain volumes from the UK Biobank cohort[22], and by enhancing past GWAS of subcortical volumes and cortical morphology [23–25]. Together, our analyses establish ways by which AGENT-P can support the full arc of neuroimaging TWAS.

### AGENT-P integrates four popular TWAS methods

AGENT-P includes four of the most popular methods for doing TWAS: PrediXcan/S-PrediXcan[10,26], FUSION[11], UTMOST[27], and Joint-Tissue Imputation[28]. All these methods fit models that estimate genetically regulated gene expression as a linear combination of SNPs that are close to the gene of interest along the genome. This linearity has two benefits. First, it makes it easy to trace associations from SNPs to genes. Second, it can be used to enhance GWAS results with TWAS, a property we make use of below. Nonlinear approaches, including deep-learning-based models of gene expression [29– 31], can capture more complex relationships, but at the expense of these advantages and currently explain individual-level expression variation poorly [32,33].

All models of expression in AGENT-P were trained on data that combined genotypes with gene expression in eight brain regions. These training data came from the Genotype-Tissue Expression Project (GTEx v8), a major gene-expression dataset of close to 1000 donors [4,34]. We note, however, that the models can also be trained using other datasets, including from projects such as PsychENCODE [35] or the Religious Orders Study/Memory and Aging Project [36].

In practice, the individual models differ in training methodology. These differences include the choice of individual SNPs as regressors, the inclusion of expression from other tissues, and the type of regularization **(Table 1)**. For example, PrediXcan and FUSION train to predict expression using only data from tissues of interest, whereas UTMOST and Joint-Tissue Imputation also include expression from other tissues as part of their training. Such cross-tissue or joint-tissue training can improve prediction when tissue-specific training samples are limited [27,28], as is often the case for brain regional data.

**Table 1.** Methods for imputation of gene expression available in AGENT-P.

| *Method name* | *Tissue Context* | *Inputs* | *Training* |
|---|---|---|---|
| FUSION [11] | Single-tissue | GWAS summary statistics, population reference data | Bayesian sparse linear mixed models |
| PrediXcan [10] | Single-tissue | Expression training data | Elastic-net regression |
| S-PrediXcan* [26] | Single-tissue | GWAS summary statistics, expression training data, population reference data | Combines PrediXcan weights with GWAS effects |
| UTMOST [27] | Multi-tissue | Expression training data | Multivariate regularized re-gression |
| Joint-Tissue Imputation [28] | Multi-tissue | Expression training data, regulatory elements | Elastic-net regression, fol-lowed by aggregation |
| * S-PrediXcan is an extension of PrediXcan that works with GWAS summary statistics. |  |  |  |

Together, these approaches yield overlapping but distinct sets of genes available for association testing. Of the 20,417 unique genes represented across the 32 model sets, 7,546 were common to all four approaches, while 11,523 were common to at least three. The absence of a trained model for a particular gene may reflect limited training samples (particularly in PrediXcan and FUSION, which use single-tissue training) or insufficient statistical support for model fitting or retention. These differences determine which genes can be tested in each analysis and thus contribute to variation in the number of identified associations.

To assess the agreement between these distinct approaches, we compared four TWAS methods on regional brain volumes from 39,565 UK Biobank participants [16] **(Figure 2)**. For each pair of TWAS approaches, we compared −log_10_ p-values of all genes tested by both approaches. These correlations were generally high, with a median of 0.87 (95% CI, 0.84–0.88). Among genes detected at *p*_Bonferroni_ < 0.05, each pair of approaches had a median overlap coefficient of 80.3% (95% CI, 77.1–82.5%). The approaches therefore recovered overlapping but non-identical sets of significant genes: in every volume, each approach identified significant genes not detected by any other approach (median, 7; 95% CI, 5–10), and a median of only 37% (95% CI, 29%–43%) of significant genes were detected by all four approaches.

**Figure 2.**
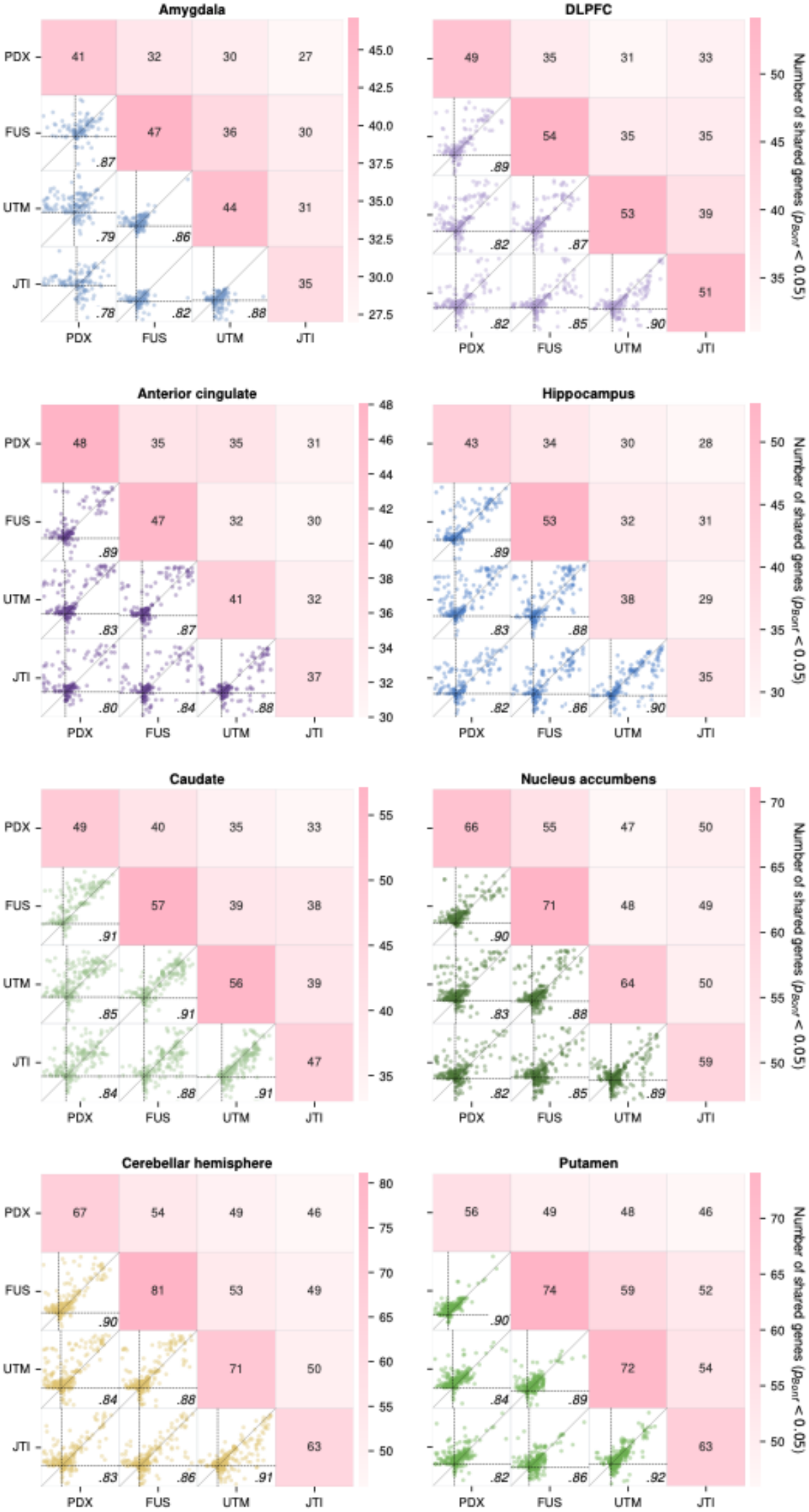
Shared gene-volume associations across four different sets of TWAS models of gene expression. Diagonal heatmap squares show the number of significant associations at *p*_Bonferroni_ < 0.05 for each of the eight brain-region volumes when using models of gene expression from four different TWAS approaches: PrediXcan (PDX), FUSION (FUS), UTMOST (UTM), and Joint-Tissue Imputation (JTI). Counts in the upper triangles show the number of shared associations between each pair of TWAS approaches based on the p-value threshold. Each scatter plot in the lower triangles shows −log_10_ p-values of associations that are significant (*p*_Bonferroni_ < 0.05) for at least one of the two TWAS approaches. Dashed lines mark the median Bonferroni threshold across the eight regional model sets of each approach. The number in each plot is the Pearson correlation across all associations tested by both approaches.

## AGENT-P can enhance existing GWAS through summary TWAS

As we mentioned above, AGENT-P supports genotype-level (direct) and summary-level (indirect) implementations of TWAS. Genotype-level TWAS first estimates gene expression from individual genomes and then directly associates this expression with phenotypes. By contrast, summary-level TWAS combines GWAS results, or summary statistics, with expression models to estimate transcriptome-wide associations without using individual-level genotypes.

Previous work in computational genomics established a close relationship between genotype- and summary-level TWAS [11]. Here, we validated this relationship by confirming that summary-level TWAS closely reproduced the associations obtained using individual-level data. We did genotype-level TWAS for eight regional brain volumes in 39,565 UK Biobank participants using all 32 gene-expression model sets. In parallel, we did GWAS of the same volumes in the same cohort and used the resulting summary statistics to do summary-level TWAS.

We found that genotype- and summary-level TWAS showed strongly similar association results across all TWAS methods and brain regions **(Figure 3)**, with Pearson correlation between −log_10_ p-values that ranged as 0.985 ≤ *r*_*p*_ ≤ 0.999. Neuroimaging studies have many GWAS results, but few easily accessible individual genotypes. Summary-level TWAS, therefore, allows us to enhance GWAS with additional gene-trait associations. For simplicity, we use summary-level TWAS for all our subsequent analyses.

**Figure 3.**
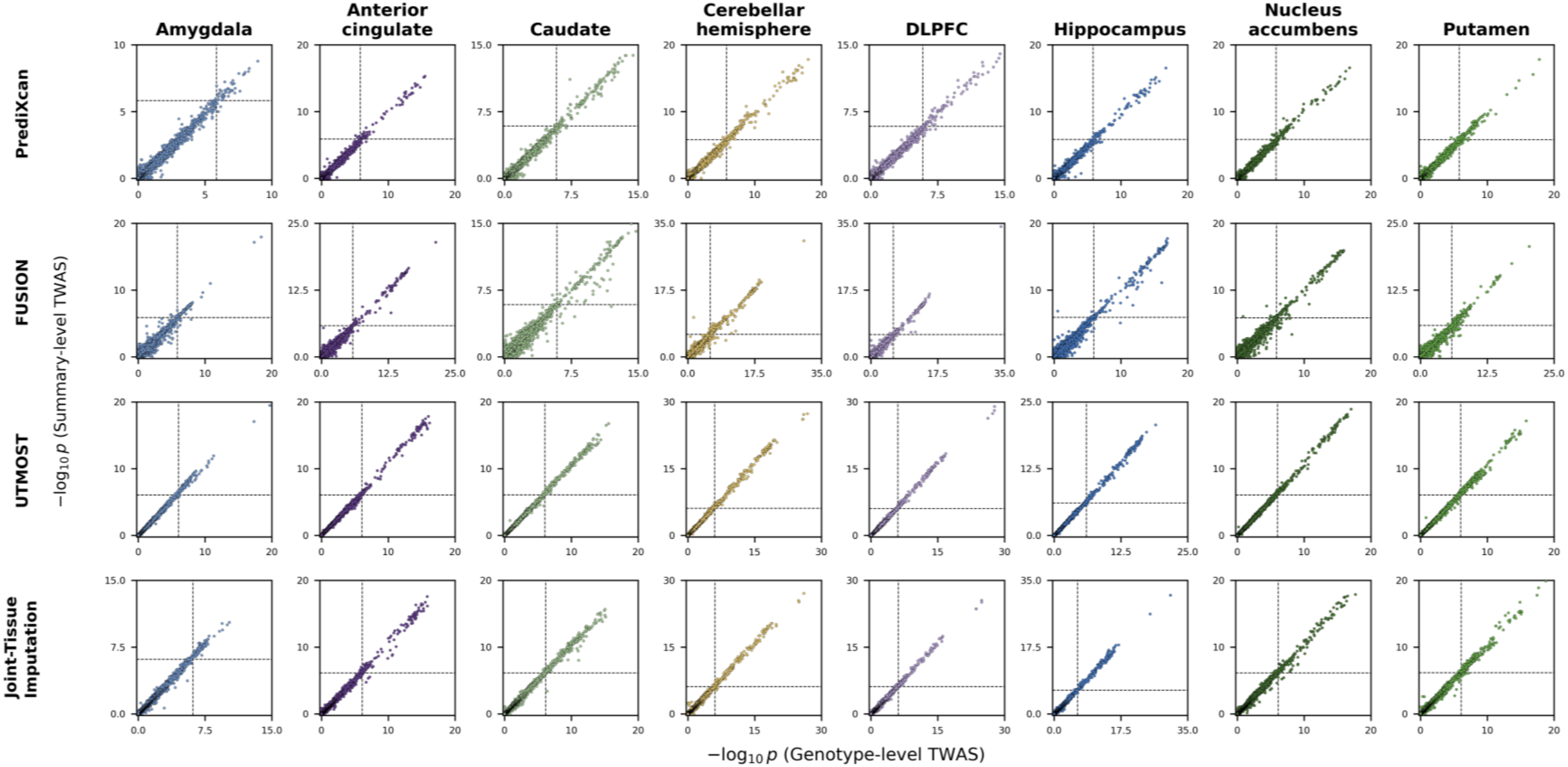
Gray-matter volume associations between −log10 p-values for genotype-level and summary-level TWAS, across methods and brain regions. The horizontal axis shows − log10 p-values of genotype-level TWAS, while the vertical axis shows − log10 p-values of summary-level TWAS. Dashed lines denote the Bonferroni threshold of *p*_Bonferroni_ < 0.05.

### AGENT-P finds associations not detected by GWAS

We next directly compared associations of summary-level TWAS with those detected by GWAS of the same volumes in the same cohort (**Figure 4**; **Supplementary Figure 1**). Such a comparison is nontrivial because the two analyses operate at different resolutions of genes and variants. Here, we compared these analyses by using MAGMA[37], a widely used method that aggregates GWAS results into gene-level values without estimating genetically regulated expression. Since MAGMA does not depend on expression models, it can be applied to all genes in the genome. Here, to allow for more direct comparisons, we restricted MAGMA analyses to genes that had separate estimates of gene expression.

**Figure 4.**
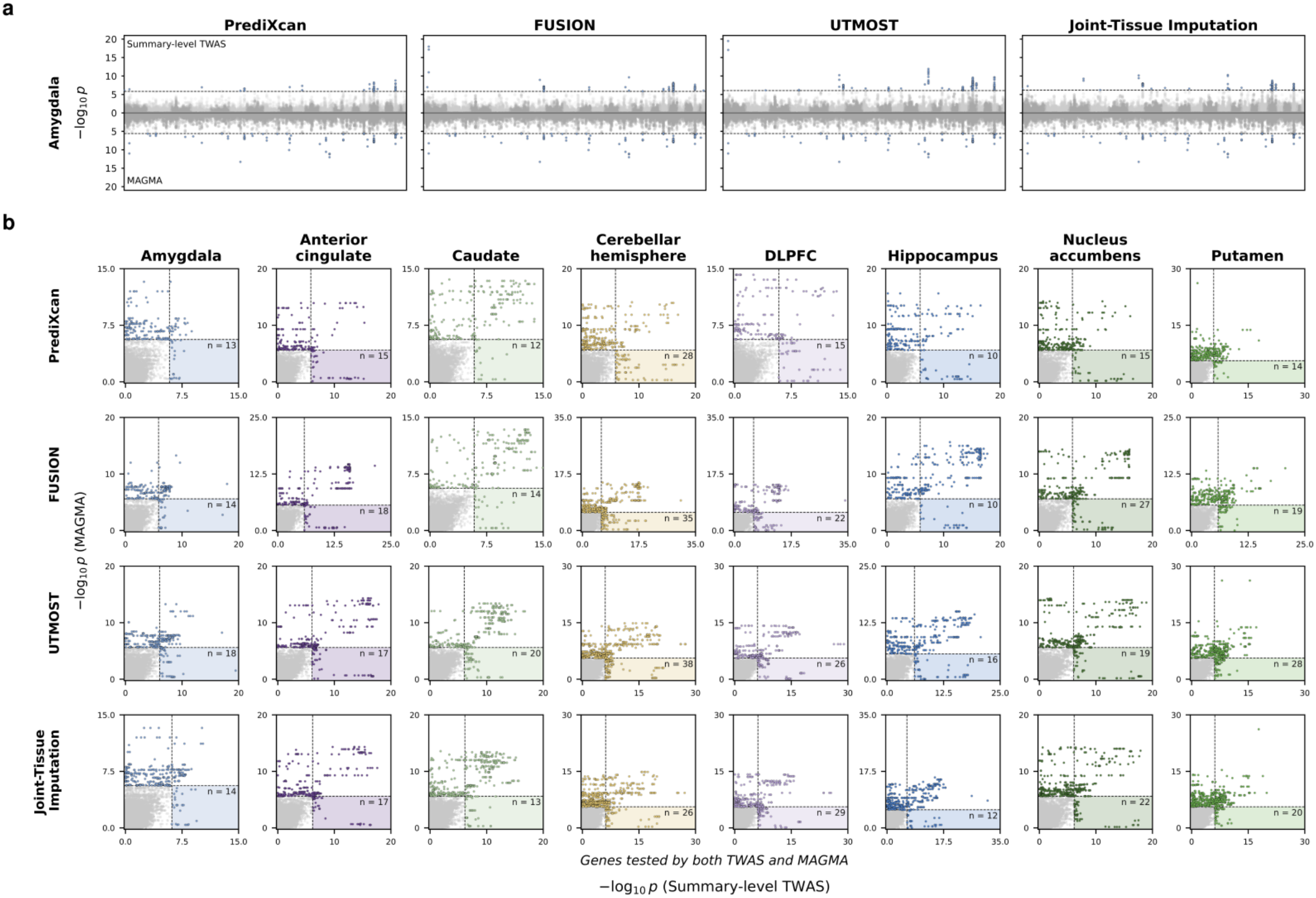
Summary-level TWAS and gene-level GWAS (MAGMA) associations with regional gray-matter volumes. (a) Miami plots of amygdala volumes for each TWAS approach. The upper half shows −log_10_ p-values from summary-level TWAS, with genes plotted by genomic position. The lower half shows −log_10_ p-values from MAGMA for the same phenotype. Colored points are Bonferroni-significant gene-trait associations, and dashed lines mark the Bonferroni thresholds (*p*_Bonferroni_ < 0.05). Miami plots for all eight volume phenotypes are shown in Supplementary Figure 1. (b) Comparison of −log_10_ p-values from summary-level TWAS (horizontal axis) and MAGMA (vertical axis) for each method (rows) and regional volume (columns). Each point represents the TWAS association of a gene’s expression, predicted by one brain-tissue expression model, plotted against that gene’s MAGMA association. Colored points are Bonferroni-significant associations in either approach; gray points are significant in neither. Dashed lines mark the Bonferroni thresholds as in (a). The shaded area marks associations significant in TWAS but not in MAGMA, and n gives the number of distinct TWAS-only genes in each panel. Only genes tested by both analyses are shown.

Both analyses detected associations at many of the same loci (**Figure 4a**). At the gene level, summary-level TWAS and MAGMA −log_10_ p-values were moderately correlated across the 32 method-volume comparisons, with a median Pearson correlation *r*_*p*_ = 0.64 (95% CI, 0.60–0.67). Median correlations were lowest for PrediXcan (0.52), followed by JTI (0.62), UTMOST (0.67), and FUSION (0.68). For Bonferroni-significant genes tested by both analyses, TWAS and MAGMA had a median overlap coefficient of 65.0% (95% CI, 60.9–70.0%). Summary-level TWAS additionally identified a median of 18 genes per comparison (95% CI, 14–22) that did not reach Bonferroni significance in MAGMA (**Figure 4b**). This moderate agreement was consistent with the different scopes of the analyses: GWAS captures genetic associations without specifying an expression-mediated mechanism, whereas TWAS tests associations with genetically predicted expression[38].

### Meta-analyses of TWAS brain regions and model types

The four summary TWAS approaches gave different results, consistent with differences in their model-training strategies. To compare the approaches directly, we evaluated each volume with the expression model trained in the same brain region. This matching ensured that differences among approaches reflected the methods themselves rather than differences in the genes and regions each approach covers. Under this comparison, the median number of Bonferroni-significant genes per volume ranged from 17 for PrediXcan to 28 for UTMOST ( **Figure 5a**). These variations among expression-prediction models motivated us to integrate evidence across TWAS approaches and brain regions. Such integration can increase the statistical power of consistently significant associations [39–41]. Here, we integrated these models with a type of TWAS meta-analysis based on the aggregated Cauchy association test (ACAT)[21]. For each association, this test combines the available p-values across four approaches and eight regional model sets, yielding a single association. We included genes in the meta-analysis if we had TWAS p-values from at least 4 of the 32 approach-region combinations, so that each combined p-value reflected evidence from multiple model sets and was less sensitive to any single model.

**Figure 5.**
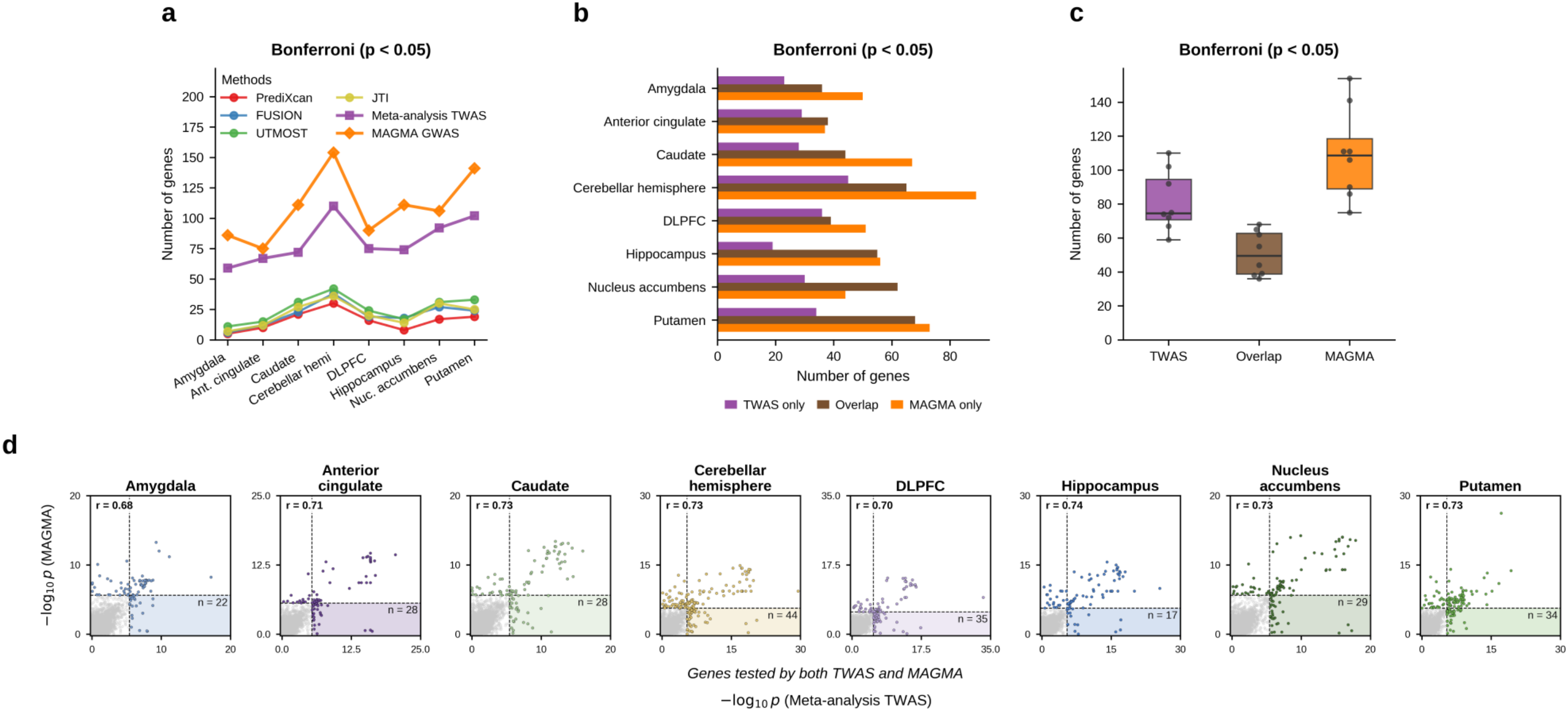
Meta-analysis of gene-volume associations across summary-level TWAS and comparison with gene-level GWAS (MAGMA). **(a)** Number of genes significantly associated (*p*_Bonferroni_ < 0.05) with each regional gray-matter volume, by each summary-level TWAS method, by meta-analysis TWAS and by MAGMA. (b) For each regional volume, the number of genes significant by meta-analysis TWAS only, by both meta-analysis TWAS and MAGMA (overlap), or by MAGMA only (*p*_Bonferroni_ < 0.05). (c) Distributions across the eight regional volumes of the number of genes significant by meta-analysis TWAS, by both analyses (overlap), or by MAGMA. Points represent individual regional volumes (*p*_Bonferroni_ < 0.05). (d) Comparison of −log_10_ p-values from meta-analysis TWAS (horizontal axis) and MAGMA (vertical axis) for each regional volume. Each point represents one gene. Colored points are Bonferroni-significant associations in meta-analysis TWAS or MAGMA, and gray points are significant in neither. Dashed lines mark the Bonferroni thresholds. Shaded regions indicate genes significant only in meta-analysis TWAS; n denotes their number, and r denotes the Pearson correlation across genes. Only genes tested by both analyses are shown; genes significant in one analysis but untested by the other are counted in (a–c) but not plotted.

We applied the ACAT meta-analysis to the summary TWAS results from the previous section, combining the four approaches across all eight regional brain volumes to obtain a single association per gene and phenotype (**Supplementary Figure 2**). Across volumes, the meta-analysis TWAS identified a median of 75 genes, compared with medians of 17–28 genes for the summary-level TWAS approaches (**Figure 5a**).

We next compared the meta-analysis results with gene-level GWAS. Of the 59–110 genes identified by the meta-analysis per volume, 36–68 were also significant in MAGMA, whereas 19–45 did not reach Bonferroni significance in MAGMA (**Figure 5b**). MAGMA identified more genes overall (75–154 per volume), consistent with the broader scope of GWAS described above. These overlapping but distinct discovery patterns were consistent across regional volumes (**Figure 5c**).

At the level of individual genes, meta-analysis TWAS and MAGMA −log_10_ p-values were strongly correlated, with a median Pearson correlation of 0.73 (95% CI, 0.68–0.74) across the 13,075 genes evaluated by both analyses (**Figure 5d**). Nevertheless, several genes identified exclusively by the TWAS meta-analysis had previously reported associations with related brain phenotypes. For putamen volume, CDC42SE2 was significant in the meta-analysis (*p* = 4.9 × 10^−7^) but not in MAGMA (*p* = 4.2 × 10^−3^), and no nearby variant reached genome-wide significance in our GWAS. Variants near CDC42SE2 were associated with subcortical volume and basal ganglia structure in previous GWAS [42,43]. For amygdala volume, TFDP2 reached significance in the meta-analysis (*p* = 1.6 × 10^−9^) but did not meet the Bonferroni significance threshold in MAGMA (*p* = 8.0 × 10^−6^). A previous GWAS associated a variant within TFDP2 with mean bilateral amygdala volume[44]. Together, these additional discoveries and complementary associations highlight the value of integrating TWAS evidence to identify candidate gene–phenotype associations that may not be captured by GWAS.

### Using AGENT-P to enhance external GWAS

#### Regional brain volumes

We next applied the meta-analysis TWAS workflow to enhance prominent results from previously published GWAS. First, we considered targeted associations with the ENIGMA consortium GWAS of subcortical and intracranial volumes by Hibar et al. [24], and the UK Biobank GWAS of left-hemisphere regional volumes by Smith et al. [23]. For each phenotype, we compared meta-analysis TWAS with MAGMA applied to the same summary statistics. **Figure 6a–b** summarizes the number of significant genes for all phenotypes of each study. **Figure 6c–d** shows hippocampal, putamen, and intracranial volumes from Hibar et al., and hippocampal, amygdala, and caudate volumes from Smith et al.; Miami and scatter plots for the remaining phenotypes are shown in **Supplementary Figures 3–4. Supplementary Table 1** lists the genomic loci reported by the two studies, each marked by its lead variant. For each locus, it lists the genes mapped to the locus, nearby genes identified only by the meta-analysis, and the MAGMA and TWAS status of each gene.

**Figure 6.**
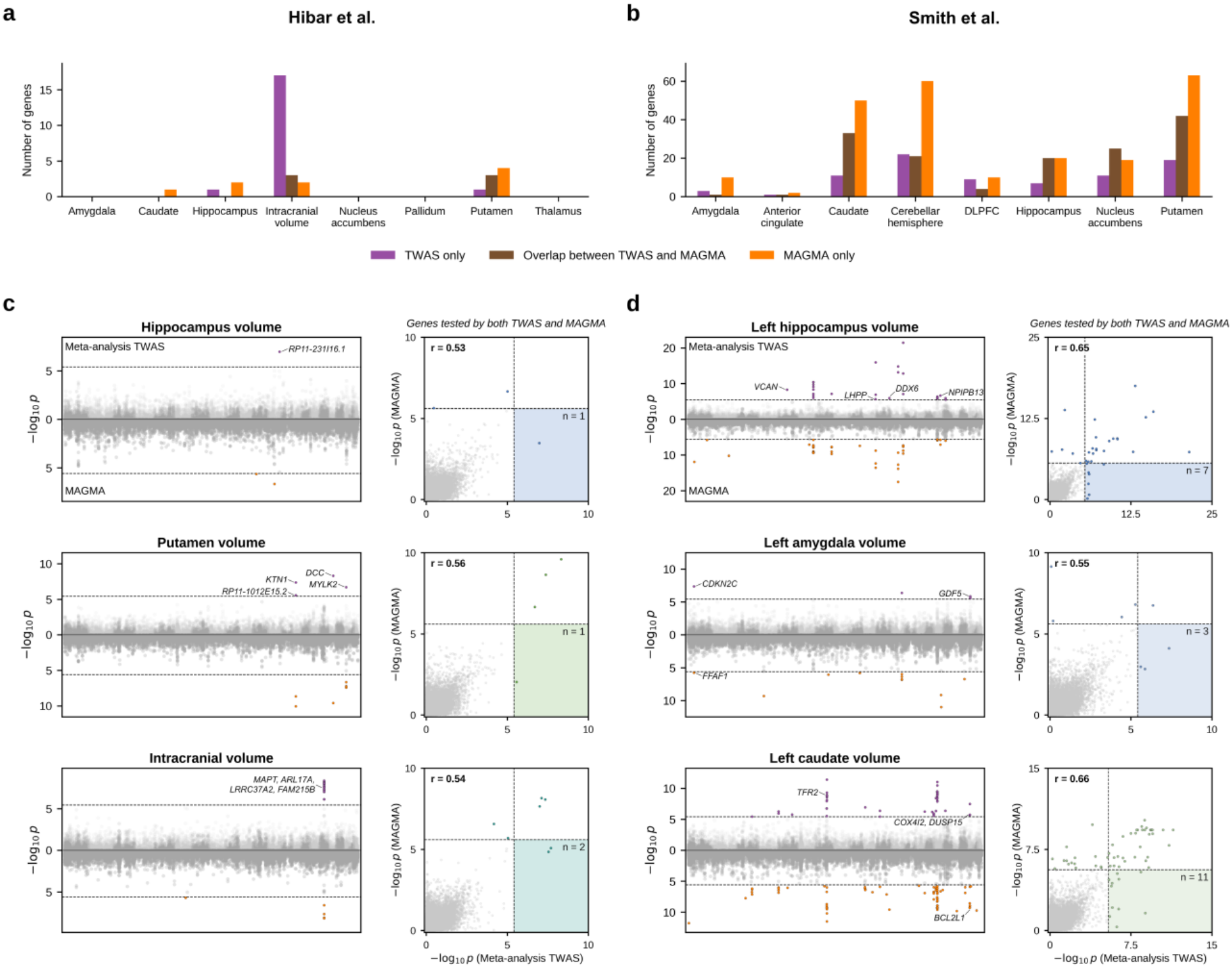
Comparison of meta-analysis TWAS and MAGMA using external GWAS of brain volumes. (a, b) Numbers of genes significant only in meta-analysis TWAS, in both analyses, or only in MAGMA, across all eight volume phenotypes from Hibar et al. [24] (a) and all eight left-hemisphere regional volumes from Smith et al. [23] (b). (c) Results for hippocampal, putamen, and intracranial volumes from Hibar et al. Miami plots (left) show gene-level −log_10_ p-values from meta-analysis TWAS (upper) and MAGMA (lower), ordered by genomic position. Scatter plots (right) compare −log_10_ p-values for genes tested by both analyses of the same phenotype. Colored points are Bonferroni-significant associations in meta-analysis TWAS or MAGMA, and dashed lines mark the corresponding thresholds (*p*_Bonferroni_ < 0.05). Shaded regions indicate genes significant only in meta-analysis TWAS; n denotes their number, and r denotes the Pearson correlation across genes. Only genes tested by both analyses are plotted in the scatter plots; genes significant in one analysis but untested by the other are included in the counts in (a,b). Selected genes discussed in the text are labeled. (d) Results for left hippocampal, amygdala, and caudate volumes from Smith et al., displayed as in (c). See Supplementary Figures 3-4 for all associations.

In Hibar et al., significant genes were concentrated in hippocampal, putamen, and intracranial volumes, and the remaining five volumes yielded at most one significant gene in either analysis **(Figure 6a)**. In Smith et al., meta-analysis TWAS identified 1–22 genes per volume that were not significant in MAGMA, across all eight volumes **(Figure 6b)**. Across all phenotypes of both studies, meta-analysis TWAS and MAGMA −log_10_ p-values were moderately correlated, with a median Pearson correlation of *r*_*p*_ = 0.54 (95% CI, 0.47–0.57) for Hibar et al. and *r*_*p*_ = 0.65 (95% CI, 0.52–0.69) for Smith et al. **(Figure 6c-d; Supplementary Figures 3-4)**.

In Hibar et al. **(Figure 6c)**, for hippocampal volume, the meta-analysis identified RP11-231I16.1 (*p* = 1.1 × 10^−7^) near the lead variant of the HRK locus reported by Hibar et al. This gene was also significant in the meta-analysis of left hippocampal volume of Smith et al. (*p* = 3.3 × 10^−22^ ; **Figure 6d)**. MAGMA detected in Smith et al. (*p* = 4.7 × 10^−8^) but not in Hibar et al. (*p* = 3.3 × 10^−4^).

For putamen volume, the meta-analysis identified four genes: KTN1 (*p* = 4.3 × 10^−8^), DCC (*p* = 4.8 × 10^−9^), MYLK2 (*p* = 2.0 × 10^−7^), and RP11-1012E15.2 (*p* = 2.7 × 10^−6^). KTN1 and DCC were two of the four genes reported by Hibar et al. for putamen volume. MYLK2 lies at the 20q11.21 locus that Hibar et al. reported and mapped to BCL2L1, which had too few expression models for the meta-analysis. MYLK2 has also been linked to lifespan variation in putamen volume [45] and to Parkinson’s disease in a multi-ancestry meta-analysis [46]. KTN1, DCC, and MYLK2 were also significant in MAGMA, whereas RP11-1012E15.2, near the lead variant of KTN1, was identified only by the meta-analysis. Finally, all four genes also reached Bonferroni significance for putamen volume in our independent UK Biobank cohort.

For intracranial volume, all 20 genes identified by meta-analysis TWAS, including the 17 identified by TWAS alone, lie at 17q21.31, the locus reported by Hibar et al. near CRHR1 and MAPT. This region harbors a common inversion polymorphism (the H1 and H2 haplotypes) that suppresses recombination, resulting in extensive linkage disequilibrium across the locus [47,48]. These associations therefore likely reflect a single locus-level signal rather than independent gene-level associations. Fifteen of these genes could not be tested by MAGMA since the GWAS summary statistics contained no variants within their gene windows. Three of them (ARL17A, LRRC37A2, and FAM215B) were previously associated with intracranial volume in a TWAS of the same consortium data [49].

In Smith et al. **(Figure 6d)**, our meta-analysis identified 27 Bonferroni-significant genes for left hippocampal volume, of which 20 were also significant in MAGMA. Among the genes identified by meta-analysis TWAS alone, VCAN and DDX6 (*p* = 4.8 × 10^−9^ and *p* = 1.1 × 10^−6^, respectively) were associated with hippocampal volume in previous studies [50]. DDX6 was not significant in MAGMA (*p* = 6.7 × 10^−5^), and no nearby variant reached genome-wide significance in the GWAS. LHPP was significant in the meta-analysis (*p* = 2.1 × 10^−6^) but not in MAGMA, and lies near the lead variant of a locus reported by Smith et al.

For amygdala volume, the lead variant at 1p32.3 mapped to FAF1, which was significant in MAGMA but had too few expression models for the meta-analysis. Instead, meta-analysis TWAS identified CDKN2C (*p* = 4.4 × 10^−8^) near the same lead variant. The meta-analysis also identified GDF5 (*p* = 1.4 × 10^−6^), which was not near variants reported by Smith et al. but lay near a variant reported for amygdala volume in previous studies [44].

For caudate volume, the lead variant at 20q11.21 mapped to BCL2L1, which was significant in MAGMA, whereas the meta-analysis identified COX4I2 and DUSP15 at the same locus (*p* = 2.1 × 10^−6^ and *p* = 1.7 × 10^−6^, respectively). Similarly, TFR2 (*p* = 1.5 × 10^−9^) lay near a variant reported for caudate volume in another GWAS study [51]. **Supplementary Table 2** lists all genes identified only by meta-analysis TWAS that lie outside the loci reported by the source GWAS but near variants reported for the same phenotype in other GWAS.

Overall, we found congruence between genes identified in the GWAS and meta-analysis TWAS, while also identifying several biologically relevant genes in the meta-analysis TWAS that were not reported in the corresponding GWAS.

To extend our analyses beyond regional brain volumes, we applied AGENT-P to GWAS for cortical surface area and thickness across 34 Desikan-Killiany cortical regions from Grasby et al. [25]. We did this because, in general, it is meaningful to compute TWAS associations between the expression of genes in one region and a neural phenotype in another region (because of known inter-regional similarities in gene expression and organization). These analyses were adjusted for total surface area or mean cortical thickness, respectively. The TWAS meta-analysis identified Bonferroni-significant associations for 32 surface-area traits and 20 thickness traits, comprising 217 and 104 gene-trait associations, respectively. These results therefore extend the application of AGENT-P to complementary measures of cortical morphology **(Figure 7)**.

**Figure 7.**
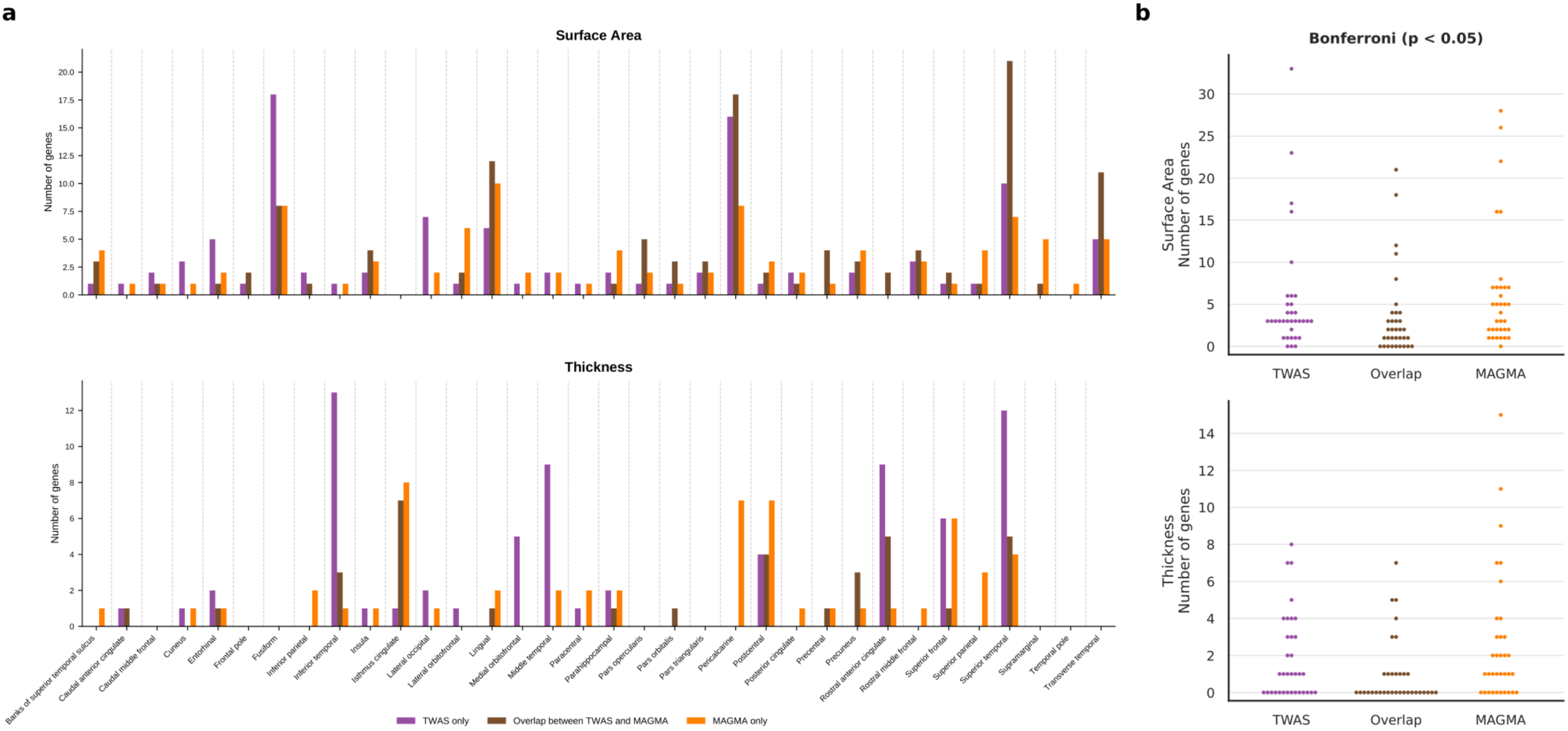
Comparison of TWAS meta-analysis and gene-level GWAS associations for cortical surface area and thickness from Grasby et al. [25]. (a) Numbers of genes significant only in meta-analysis TWAS, in both analyses, or only in MAGMA, across cortical surface area (upper panel) and thickness (lower panel) at *p*_Bonferroni_ < 0.05. Genes significant in one analysis but untested by the other are included in the counts. (b) Swarm plot summaries of TWAS and MAGMA gene counts and their overlap across cortical traits at *p*_Bonferroni_ < 0.05. Each point represents a cortical trait. Surface area and thickness are shown in the upper and lower rows, respectively, in both panels. Plots for all phenotypes are shown in Supplementary Figure 5.

Among genes evaluated by both analyses, 57% of TWAS-significant surface-area associations and 49% of thickness associations were also significant in MAGMA. Beyond these shared findings, the meta-analysis identified 77 associations involving 63 genes across 29 surface-area traits and 32 associations involving 29 genes across 14 thickness traits that did not reach Bonferroni significance in MAGMA. **Figure 7a** additionally counts associations with genes that MAGMA could not test (36 for surface area and 41 for thickness), most of which lie at 17q21.31 (26 and 37, respectively), the locus discussed above for intracranial volume.

For example, PRTFDC1 was associated with caudal anterior cingulate surface area in the TWAS meta-analysis (*p* = 7.5 × 10^−8^) but not after Bonferroni correction in MAGMA (*p* = 1.8 × 10^−3^). The lead variant at this locus, rs4747503, was associated with caudal anterior cingulate surface area and annotated as an expression quantitative trait locus for PRTFDC1 in Grasby et al. [25]. Additional TWAS-only candidates were supported by published association evidence for cortical phenotypes, including NHSL1, CENPW and WNT2B for cortical surface area, and TSPAN10 and TRIOBP for cortical thickness [25,52-54].

## Discussion

We developed AGENT-P, a comprehensive TWAS pipeline for neuroimaging researchers. We showed the utility of the pipeline by doing TWAS on regional gray-matter volumes in the UK Biobank and on three GWAS of subcortical volume and cortical morphology. We validated the use of TWAS directly on GWAS results (summary statistics), without the need to access the original genotypes, and combined the individual methods within a meta-analysis.

TWAS enhance neuroimaging genomics by turning genetic associations into testable hypotheses about specific genes and their expression, and by detecting genes that gene-level GWAS can miss. Specifically, because the expression models we adopted are linear, a summary TWAS association is essentially a re-weighting of GWAS variants near the gene, with weights given by the variants’ effects on expression (by contrast, gene-level GWAS are essentially unweighted aggregations). In practice, such re-weighting can detect loci that fall below the gene-level GWAS threshold, as we found in our analyses. TWAS also simplify interpretation. Interpreting a GWAS requires mapping significant variants to genes, typically by proximity or other annotations, whereas a TWAS association is made with a gene, aggregating the evidence from multiple variants that regulate its expression. On the other hand, these methods are not without limitations. For example, they track genetic variation that predicts expression, typically common cis variants, and can miss effects mediated by other mechanisms of gene regulation [38]. They also do not account for linkage disequilibrium between neighboring genes, so a significant gene may mark a shared signal across a locus rather than an association specific to that gene, as we found at 17q21.31 for intracranial volume. The expression models are also trained mostly on European-ancestry individuals, and the results do not necessarily generalize to other ethnicities.

We also note that, while modern AI tools can quickly generate analysis code, they have not yet solved the problem of reproducibility. Generated code can differ between runs of the same prompt [55], change across repeated runs, and fail outside the native environment [56]. In this context, the adoption of human-validated software (as a tool for use by both people and AI agents) remains essential for reproducible analysis of complex datasets.

Collectively, our tools help advance neuroimaging genomics by making it easier for investigators to do TWAS, including for enhancing previous GWAS. The growing availability of genotype and imaging data from the ENIGMA, UK Biobank, and other consortia, including across the human lifespan, opens the way to new transcriptome-wide associations and could, in principle, be extended to estimate other omics data, including protein-level models and cell-type-resolved models in future maturation of single-cell and brain-network phenotypes. We hope that AGENT-P can help future studies extract more biological insight from these emerging data.

## Acknowledgments

This research has been conducted using the UK Biobank Resource under Application Number 56454.

## Methods

### AGENT-P Software

#### Overview

AGENT-P is a Python package for transcriptome-wide association studies (TWAS) of neuroimaging traits. The package integrates established tools for genotype quality control, genome-wide association studies (GWAS), and TWAS in a unified interface. Analyses are organized into projects containing the genotypes, phenotypes, covariates, and analysis results for each cohort. AGENT-P supports both genotype-level TWAS, which uses individual-level genotype data, and summary-level TWAS, which uses GWAS summary statistics. For both analysis modes, AGENT-P provides four sets of pretrained gene-expression models spanning eight brain regions. AGENT-P also implements an ACAT-based meta-analysis TWAS that integrates association evidence across four modeling approaches and eight regional model sets. Its modular design allows additional TWAS approaches and gene-expression models for other brain regions to be added without changing the rest of the workflow.

#### Implementation and availability

AGENT-P is implemented as a Python package requiring Python ≥ 3.9, with FUSION analyses run in R. It invokes PLINK 2.0 [57], BGENIX [58] and REGENIE [59] as external programs. It also bundles MetaXcan (v0.7.5) [26], FUSION [11] and LDSC (v2.0.0) [60], together with pretrained gene-expression models. AGENT-P is available on GitHub and PyPI. The repository includes a Jupyter notebook that demonstrates genotype-level and summary-level TWAS on the example data, and that can be run online in Google Colab without local installation.

#### Genotype Quality Control

AGENT-P uses PLINK 2.0 [57] to perform variant-level quality control of individual-level genotype data before GWAS and genotype-level TWAS. All thresholds are user-configurable in AGENT-P; we used the default settings in this study. We first restricted the data to SNPs and converted imputed dosages to hard calls using a hard-call threshold of 0.1. We then excluded variants with missingness > 5% or minor allele frequency < 1%, and removed variants with duplicate identifiers. Finally, we excluded variants that deviated from Hardy-Weinberg equilibrium (*p* < 1 × 10^−5^). Retained variants were saved in BGEN v1.2 format and indexed with BGENIX [58] for subsequent analyses.

#### GWAS

AGENT-P performs GWAS with REGENIE [59]. It tests each variant for association under an additive model, chromosome by chromosome, using the LOCO prediction for that chromosome as an offset. Results are then combined across chromosomes into one set of summary statistics per phenotype. In this study, we analyzed the eight regional gray-matter volumes in 39,565 UK Biobank participants, adjusting for age, sex, and the first 40 genetic principal components. These summary statistics served as input for summary-level TWAS and MAGMA.

#### Gene Expression Models

AGENT-P includes pretrained gene-expression models from four TWAS approaches: FUSION [11], Joint-Tissue Imputation (JTI) [28], PrediXcan [10,26], and UTMOST [27]. All models were trained on GTEx v8 data [4,34] for eight brain tissues: amygdala, anterior cingulate cortex, caudate, cerebellar hemisphere, DLPFC, hippocampus, putamen, and nucleus accumbens. FUSION models used European-ancestry GTEx v8 weights, whereas PrediXcan models were elastic-net models obtained from PredictDB. UTMOST and JTI used cross-tissue models that borrowed information across tissues. Each approach-tissue combination constituted one regional model set, yielding 32 model sets in total. Across the eight tissues, models were available for 11,713 genes for FUSION, 17,180 for JTI, 11,886 for PrediXcan, and 14,076 for UTMOST.

#### Genotype-level TWAS

AGENT-P performs genotype-level TWAS by first predicting genetically regulated expression (GREx) for each participant and then testing its association with each trait. For each regional model set, we extracted model SNPs from the quality-controlled UK Biobank genotypes using PLINK 2.0 [57] and matched them by rsID. For PrediXcan, UTMOST, and JTI, we extracted most likely genotypes and predicted GREx for 39,565 participants from the trained models using MetaXcan Predict (V0.7.5) [26]. For FUSION, we extracted hard-called genotypes and computed GREx as allelic scores with PLINK 2.0, using the weights of the best-performing model for each gene. For each gene and regional model set, we tested associations between GREx and each regional brain volume. Analyses were adjusted for age, sex, and the first 40 genetic principal components [22]. This yielded up to 32 association statistics per gene for each regional volume.

#### Summary-level TWAS

AGENT-P performs summary TWAS using GWAS summary statistics to test associations between genetically predicted expression and each trait, without requiring individual-level study data. We matched model SNPs to GWAS SNPs by rsID. Although the four TWAS approaches differ in model training, the PrediXcan, UTMOST, and JTI models share a common format. AGENT-P tests associations using these three model types with S-PrediXcan, implemented in MetaXcan (v0.7.5) [26]. This test combines GWAS effect sizes and standard errors with model weights and the SNP covariance matrices supplied with each model set. For FUSION, we first harmonized GWAS summary statistics using LDSC (v2.0.0) [60]. We then used the FUSION association test [11] with the 1000 Genomes European-ancestry reference panel [61] to account for linkage disequilibrium. We applied all 32 regional model sets to GWAS summary statistics for the eight UK Biobank regional volumes and to the external GWAS summary statistics. This yielded up to 32 association statistics per gene for each trait.

#### TWAS meta-analysis

We combined evidence across TWAS approaches and regional model sets using the aggregated Cauchy association test (ACAT) [21]. For each gene and trait separately, we combined the available summary TWAS p-values from the 32 regional model sets, requiring at least four available p-values. With *k* available p-values *p*_1_, …, *p*_*k*_, the ACAT test statistic is

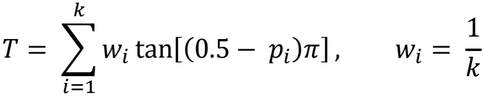

that is, the mean of Cauchy-transformed p-values. For *p*_*i*_ < 10^−15^, we replaced tan[(0.5 − *p*_*i*_)*π*] with its asymptotic approximation 1⁄(*p*_*i*_*π*) to avoid numerical overflow. Under the null hypothesis, the tail of *T* is well approximated by a standard Cauchy distribution, even when the p-values are correlated [62]. The combined p-value is therefore

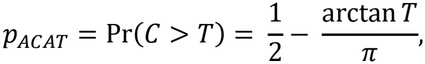

where *C* is a standard Cauchy random variable.

#### Gene-level GWAS

GWAS identify genetic variants instead of genes. To compare GWAS with TWAS at the gene level, we aggregated GWAS results to genes using MAGMA (v1.10) [37]. MAGMA links each variant to nearby genes, such as the gene that contains it or genes close to it. As a result, it may miss distant genes, since many variants lie outside genes and control the expression of genes far away along the linear genome. In our analyses, we assigned SNPs to genes using GTEx v8 gene coordinates [4] and 1000 Genomes European SNP locations [61], with windows extending 35 kb upstream and 10 kb downstream of each gene. To match the MAGMA reference data, we converted gene coordinates from GRCh38 to GRCh37 using pyliftover (52,993 of 53,288 genes converted). For each GWAS, we derived two-sided SNP p-values from z-scores in the harmonized summary statistics and used the corresponding sample sizes. Gene-level p-values were computed using the SNP-wise mean model and the 1000 Genomes European reference panel [61] to account for linkage disequilibrium. For direct comparison with TWAS, we restricted MAGMA analyses to genes tested by summary TWAS for the corresponding GWAS.

#### Genomic coordinates

For visualization and positional comparisons, SNPs from all GWAS were identified by rsID and mapped to GRCh38 positions using GTEx v8 variant annotations supplemented with dbSNP build 151 (GRCh38.p7) [4,63]. Genes were positioned at their GRCh38 start coordinates from the GTEx v8 gene annotation (GENCODE v26) [4].

### Data

#### UK Biobank

##### Participants

We studied a sample of 39,565 UK Biobank participants with available genotypes and regional brain-volume measures (mean age, 64.4 ± 7.7 years; 52.3% female). To reduce potential confounding by genetic ancestry, we included only participants classified by UK Biobank as “White British”, as described in our previous study [16]. This classification is based on self-reported White British ethnicity and similar genetic ancestry identified through principal component analysis of 147,604 LD-pruned markers across 407,219 unrelated UK Biobank participants [22].

##### Genotypes

We used UK Biobank imputed genome-wide genotypes from release v3, referenced to GRCh37 [22]. UK Biobank provided per-variant minor allele frequencies and imputation information (INFO) scores computed across its full imputed cohort. We used these statistics to retain autosomal SNPs with minor allele frequency > 1% and INFO score > 0.2.

##### Brain volumes

We used regional brain-volume measures from MRI scans acquired at the first imaging visit and processed with the UK Biobank automated brain-imaging pipeline [64]. Amygdala, caudate, cerebellar hemisphere, hippocampus, putamen, and nucleus accumbens volumes were obtained from FreeSurfer subcortical segmentations [65]. We defined anterior cingulate cortex volume as the mean of caudal and rostral anterior cingulate volumes, and dorsolateral prefrontal cortex (DLPFC) volume as the mean of caudal and rostral middle frontal volumes, all of which were obtained from FreeSurfer cortical parcellations using the Desikan-Killiany-Tourville (DKT) atlas [66]. For all eight regions, we averaged volumes across the left and right hemispheres.

#### External GWAS summary statistics

##### Hibar et al. (2015)

We obtained GWAS summary statistics for eight brain volumes from the ENIGMA2 discovery sample [24], including the mean bilateral volumes of seven subcortical structures (amygdala, caudate, hippocampus, nucleus accumbens, pallidum, putamen, and thalamus) and intracranial volume. The discovery sample combined 28 cohorts comprising 13,171 individuals of European ancestry (mean age, 39.9 ± 22.7 years; 53.3% female), including healthy individuals and patients with neurological or psychiatric disorders. The GWAS included up to 13,112–13,193 individuals per SNP for the subcortical volumes and up to 11,373 for intracranial volume. Volumes were estimated from T1-weighted MRI with FreeSurfer [65] or FSL FIRST [67]. Associations were adjusted for age, age^2^, sex, ancestry components, intracranial volume (for the subcortical volumes) and diagnosis.

##### Smith et al. (2021)

We obtained GWAS summary statistics for eight left-hemisphere regional volumes from the UK Biobank Oxford Brain Imaging Genetics (BIG40) resource [23], using the combined discovery and replication sample. This overall sample comprised 33,224 participants with brain MRI (age range 45–82 years; 52.4% female). We used left-hemisphere volumes for the six subcortical regions in our study, namely amygdala, caudate, cerebellar hemisphere, hippocampus, putamen, and nucleus accumbens, estimated with FreeSurfer subcortical segmentation [65]. For anterior cingulate cortex and DLPFC, we used left-hemisphere volumes of their DKT-atlas subregions [66]: caudal and rostral anterior cingulate, and caudal and rostral middle frontal. We analyzed each subregion separately and combined the gene-level results of its two subregions with ACAT, for both the meta-analysis TWAS and MAGMA. These measures correspond to the same UK Biobank imaging fields as our regional phenotypes, and each was available for up to 31,968 participants. Before GWAS, imaging measures were quantile-normalized, and associations were adjusted for age, sex, head size, head motion, imaging center, scan-date effects, and 40 genetic principal components [23].

##### Grasby et al. (2020)

We obtained GWAS summary statistics for regional cortical surface area and thickness from the ENIGMA3 consortium [25]. Both measures covered 34 regions of the Desikan-Killiany atlas [68] and were averaged across hemispheres. The data came from a European-ancestry discovery sample comprising 33,992 individuals from 49 cohorts (mean age, 46.8 ± 21.2 years; 51.9% female). Regional surface area and thickness were estimated with FreeSurfer [65] and adjusted for total surface area and average thickness, respectively.

