## Supplementary Figures for "Associating estimated gene expression with neuroimaging phenotypes across people and brain regions with AGENT-P"

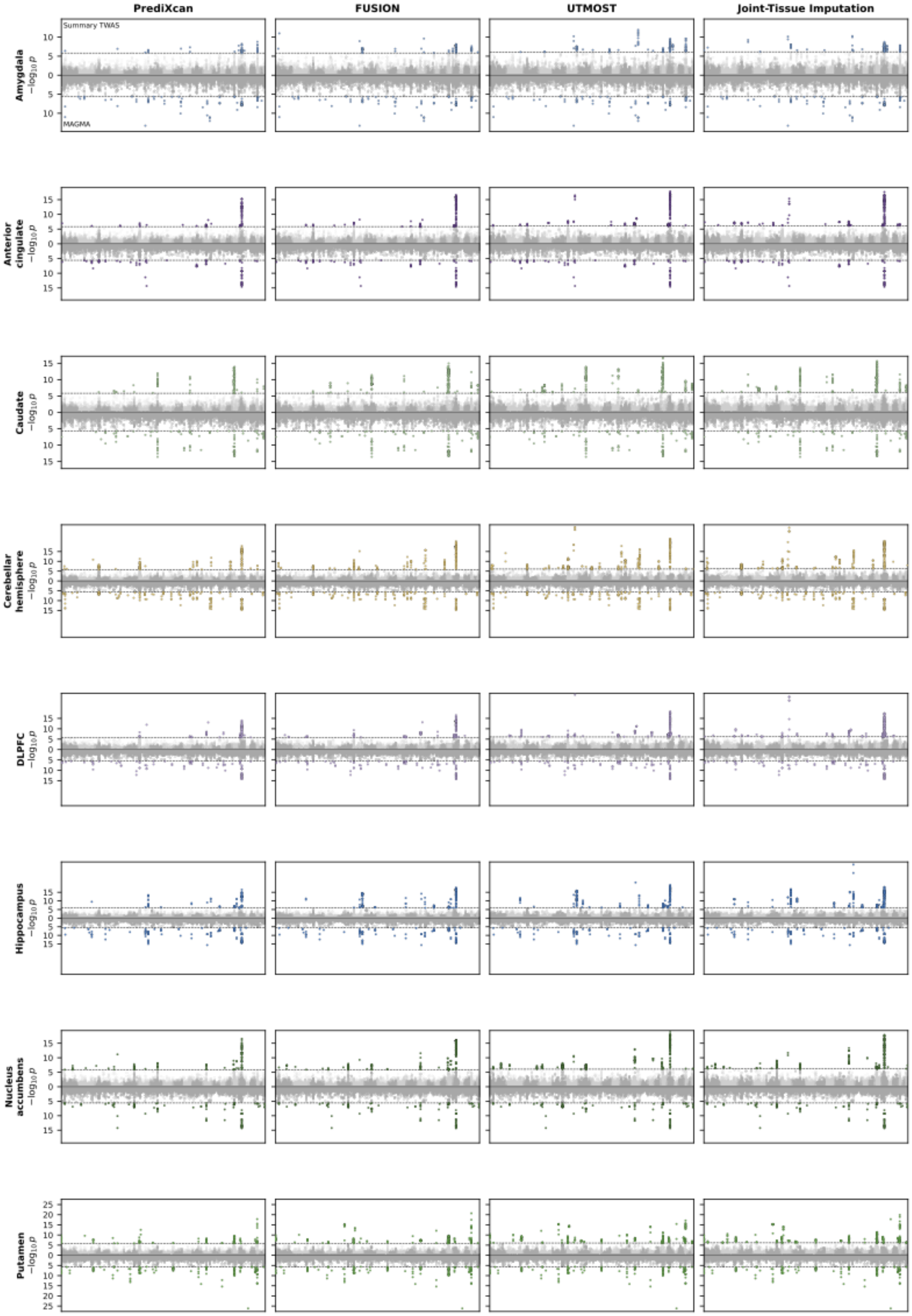


**Supplementary Figure 1. Summary-level TWAS and gene-level GWAS (MAGMA) associations for all eight regional grey-matter volumes.** Miami plots for each regional volume (rows) and TWAS approach in 39,565 UK Biobank participants. The upper half of each panel shows $-\log_{10}$ p-values from summary-level TWAS. The lower half shows $-\log_{10}$ p-values from MAGMA for the same phenotype. Genes are plotted by genomic position. Colored points are Bonferroni-significant gene-trait associations, and dashed lines mark the Bonferroni thresholds ($p_{\text{Bonferroni}} < 0.05$).

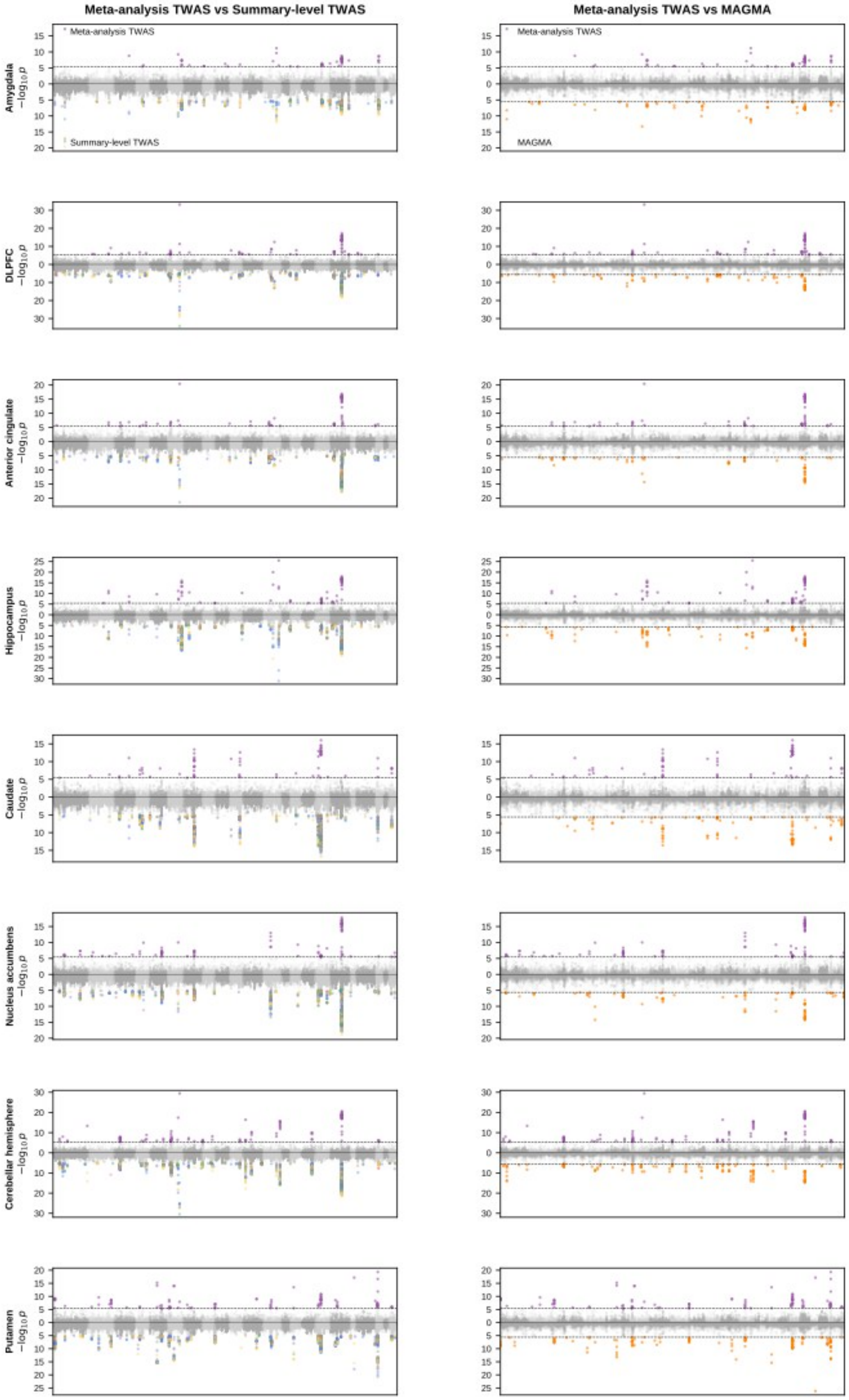


**Supplementary Figure 2. Meta-analysis TWAS compared with summary-level TWAS and MAGMA for all eight regional grey-matter volumes.** Miami plots for each regional volume (rows). The upper halves show $-\log_{10}$ p-values from meta-analysis TWAS. The lower halves show $-\log_{10}$ p-values from the individual summary-level TWAS associations of all 32 expression models (left), colored by TWAS approach, and from MAGMA (right). Genes are plotted by genomic position. Colored points are Bonferroni-significant associations ($p_{\text{Bonferroni}} < 0.05$), and dashed lines mark the corresponding thresholds.

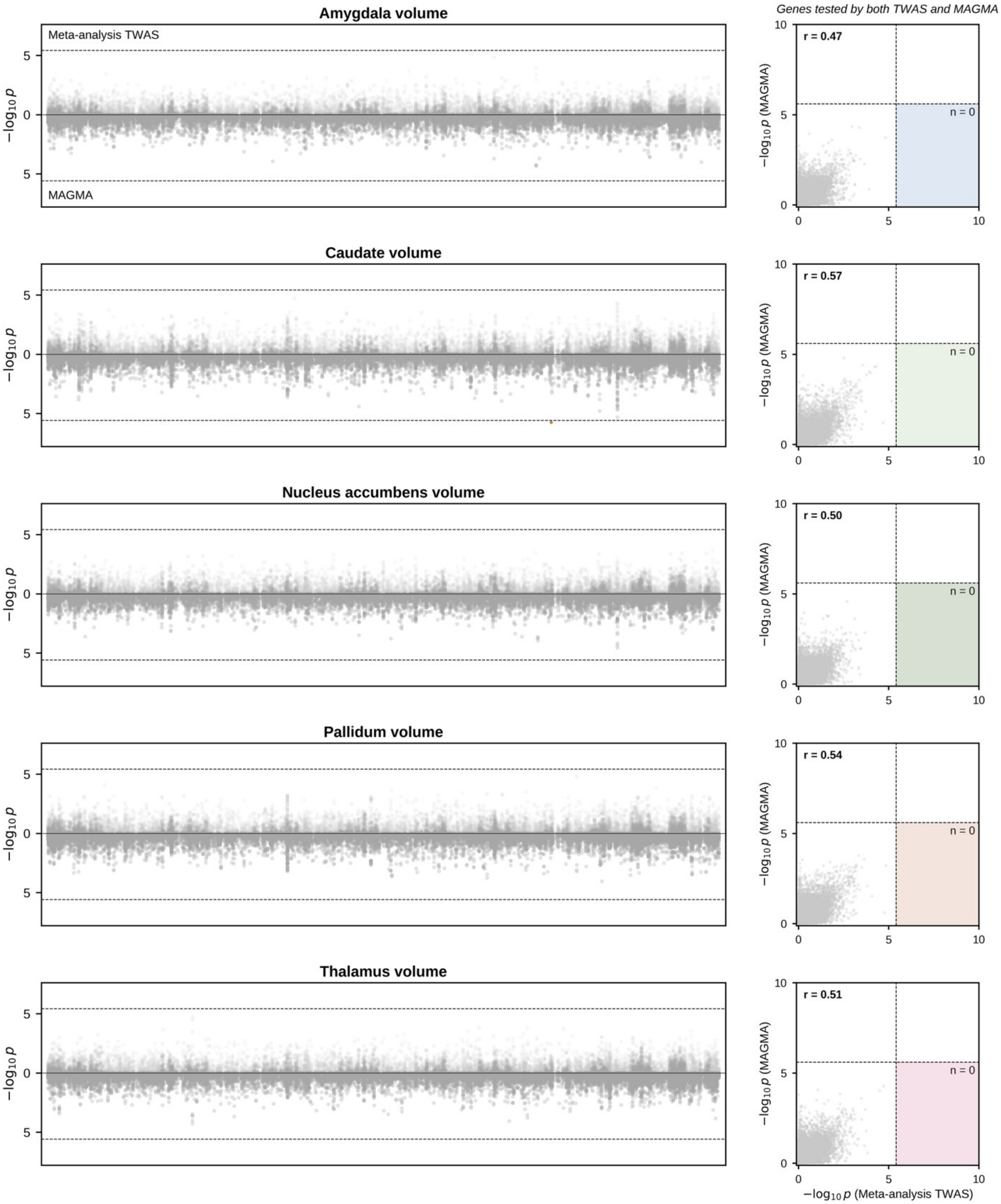



**Supplementary Figure 3. Meta-analysis TWAS and MAGMA for the brain volumes from Hibar et al.** Results for amygdala, caudate, nucleus accumbens, pallidum, and thalamus volumes, displayed as in Figure 6c. Miami plots (left) show $-\log_{10}$ p-values from meta-analysis TWAS (upper) and MAGMA (lower). Scatter plots (right) compare the two analyses for genes tested by both. Colored points are Bonferroni-significant associations ($p_{\text{Bonferroni}} < 0.05$), and dashed lines mark the Bonferroni thresholds. Shaded regions indicate genes significant only in meta-analysis TWAS. n denotes the number of these genes, and r denotes the Pearson correlation across genes.

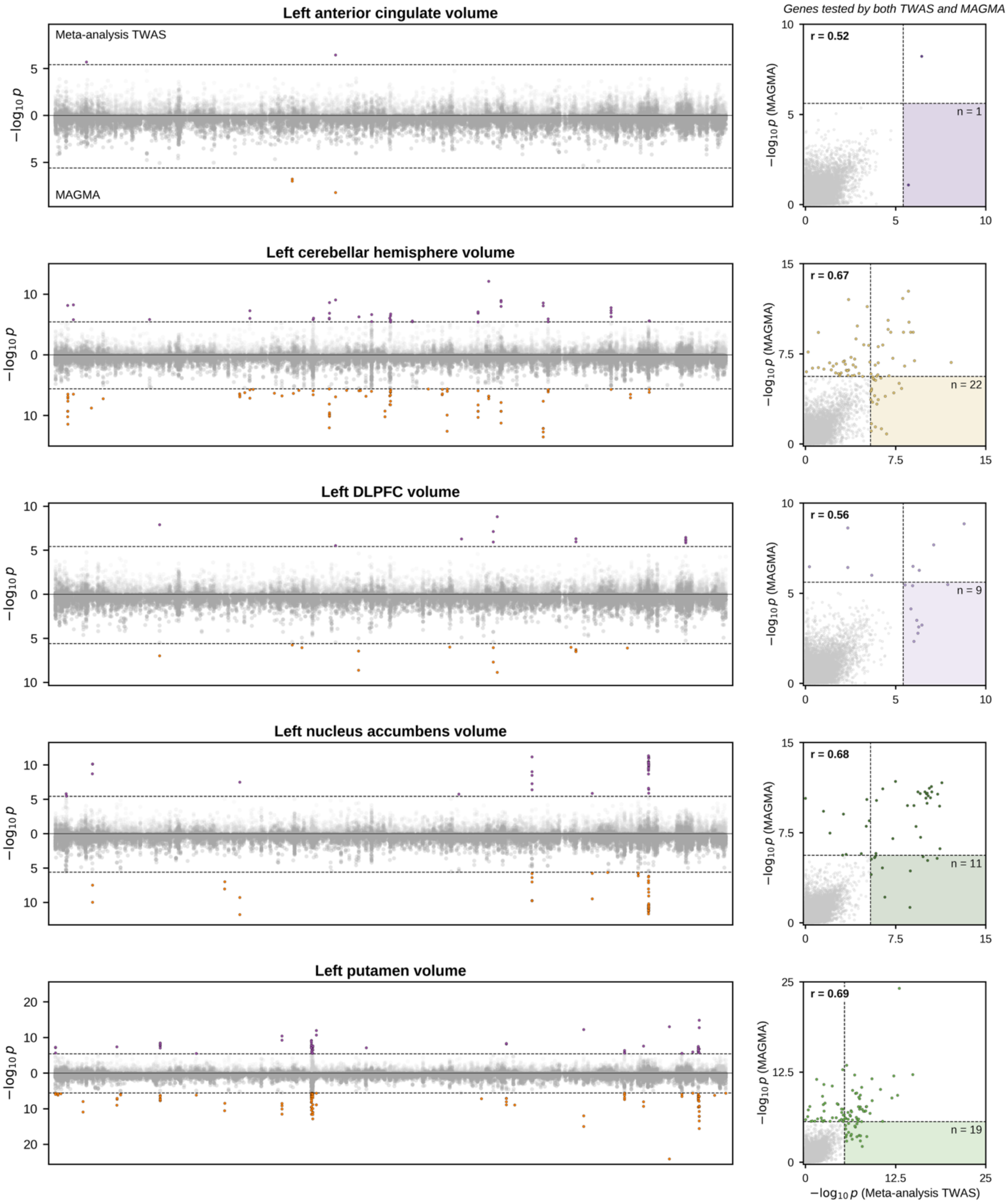


**Supplementary Figure 4. Meta-analysis TWAS and MAGMA for the left-hemisphere brain volumes from Smith et al.** Results for left anterior cingulate, cerebellar hemisphere, DLPFC, nucleus accumbens, and putamen volumes, displayed as in Figure 6c. Miami plots (left) show $-\log_{10}$ p-values from meta-analysis TWAS (upper) and MAGMA (lower). Scatter plots (right) compare the two analyses for genes tested by both. Colored points are Bonferroni-significant associations ($p_{\text{Bonferroni}} < 0.05$), and dashed lines mark the Bonferroni thresholds. Shaded regions indicate genes significant only in meta-analysis TWAS. n denotes the number of these genes, and r denotes the Pearson correlation across genes. For anterior cingulate and DLPFC volumes, results from the two subregions were combined with ACAT.

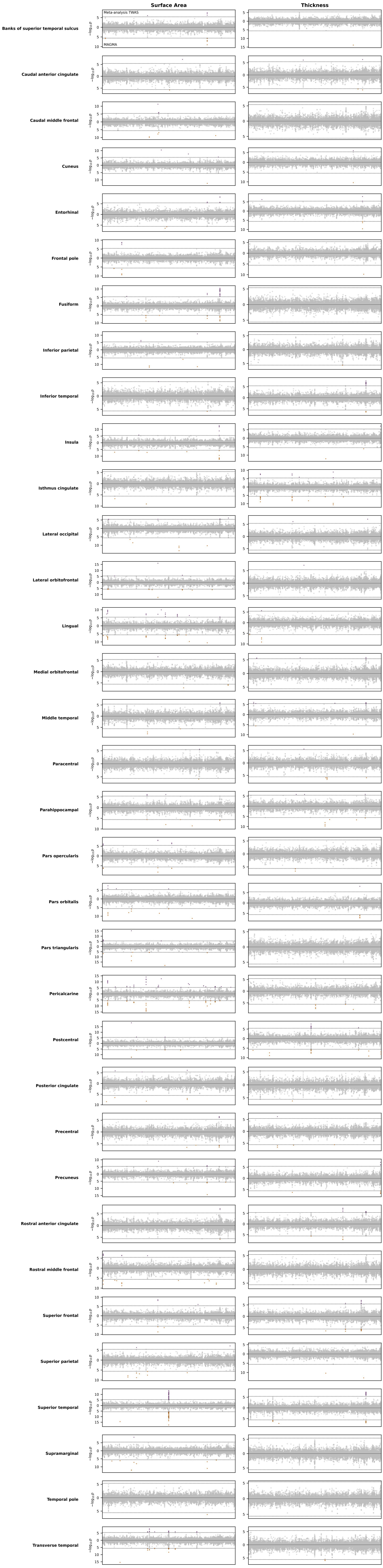

Surface Area
Thickness
Meta-analysis TWAS
MAGMA
$-\log_{10} p$
Banks of superior temporal sulcus
Caudal anterior cingulate
Caudal middle frontal
Cuneus
Entorhinal
Frontal pole
Fusiform
Inferior parietal
Inferior temporal
Insula
Isthmus cingulate
Lateral occipital
Lateral orbitofrontal
Lingual
Medial orbitofrontal
Middle temporal
Paracentral
Parahippocampal
Pars opercularis
Pars orbitalis
Pars triangularis
Pericalcarine
Postcentral
Posterior cingulate
Precentral
Precuneus
Rostral anterior cingulate
Rostral middle frontal
Superior frontal
Superior parietal
Superior temporal
Supramarginal
Temporal pole
Transverse temporal

**Supplementary Figure 5. Gene-level Miami plots for cortical surface area and thickness from Grasby et al.** Each row is one of the 34 Desikan-Killiany cortical regions. The left column shows surface area, and the right column shows thickness. Each Miami plot shows $-\log_{10}$ p-values from meta-analysis TWAS (upper) and MAGMA (lower). Genes are plotted by their genomic position. Dashed lines mark Bonferroni thresholds ($p_{\text{Bonferroni}} < 0.05$). Genes significant by meta-analysis TWAS are purple, and genes significant by MAGMA are orange.
