## Supplementary Table 1 for "Associating estimated gene expression with neuroimaging phenotypes across people and brain regions with AGENT-P"

**Supplementary Table 1.** Meta-analysis TWAS and MAGMA results for genes at GWAS loci from Hibar et al. and Smith et al. For each lead locus reported by the two GWAS studies, the table lists the genes mapped to the locus and nearby TWAS-only genes and indicates whether each gene was tested and significant in MAGMA and meta-analysis TWAS. Study, the source GWAS. Trait, the regional volume (left hemisphere for Smith et al.). Locus and Lead variant, the lead SNP of the GWAS locus. Gene, a gene at the locus. Gene to variant distance (kb), the distance between the gene and the lead variant in GRCh38. A distance of 0 means the variant lies within the gene. MAGMA and TWAS, the p-values from gene-level GWAS and meta-analysis TWAS, with “(sig)” marking Bonferroni-significant associations. A gene was absent from MAGMA if it was not in the TWAS gene set or had no SNPs in its gene window. A gene was absent from TWAS if it had no expression model or had fewer than 4 of the 32 expression models required for meta-analysis. Relationship to GWAS locus, whether the gene was reported in the original study, mapped to the lead variant in the GWAS Catalog, or was the nearest gene to a lead variant not in the GWAS Catalog. TWAS-only genes are genes significant only in meta-analysis TWAS and lie within 1 Mb of the reported lead variant.

| Study | Trait | Locus | Lead variant | Gene | Gene to variant distance (kb) | MAGMA | TWAS | Relationship to GWAS locus |
|---|---|---|---|---|---|---|---|---|
| Hibar 2015 | Caudate | 11q14.3 | rs1318862 | FAT3 | 78 | $1.1 \times 10^{-4}$ | absent (1 of 32 models, <4) | reported in Hibar 2015 + GWAS Catalog mapped gene |
| Hibar 2015 | Hippocampus | 12q24.22 | rs77956314 | HRK | 4 | absent (not in TWAS gene set) | absent (no expression model) | reported in Hibar 2015 + GWAS Catalog mapped gene |
| Hibar 2015 | Hippocampus | 12q24.22 | rs77956314 | RPL36P15 | 23 | absent (not in TWAS gene set) | absent (no expression model) | GWAS Catalog mapped gene |
| Hibar 2015 | Hippocampus | 12q24.22 | rs77956314 | RP11-231I16.1 | 92 | $3.3 \times 10^{-4}$ | $1.1 \times 10^{-7}$ (sig) | TWAS-only gene within 1 Mb |
| Hibar 2015 | Hippocampus | 12q14.3 | rs61921502 | MSRB3 | 0 | $2.2 \times 10^{-7}$ (sig) | $9.7 \times 10^{-6}$ | reported in Hibar 2015 + GWAS Catalog mapped gene |
| Hibar 2015 | Intracranial | 17q21.31 | rs17689882 | CRHR1 | 0 | $2.2 \times 10^{-8}$ (sig) | $1.0 \times 10^{-7}$ (sig) | reported in Hibar 2015 + GWAS Catalog mapped gene |
| Hibar 2015 | Intracranial | 17q21.31 | rs17689882 | MAPT | 65 | absent (no SNPs in gene window) | $7.6 \times 10^{-7}$ (sig) | reported in Hibar 2015 |
| Hibar 2015 | Intracranial | 17q21.31 | rs17689882 | GRN | 1476 | $4.7 \times 10^{-1}$ | $7.6 \times 10^{-1}$ | reported in Hibar 2015 |
| Hibar 2015 | Intracranial | 17q21.31 | rs17689882 | STH | 170 | absent (not in TWAS gene set) | absent (no expression model) | reported in Hibar 2015 |
| Hibar 2015 | Intracranial | 17q21.31 | rs17689882 | MAPT-AS1 | 0 | $8.5 \times 10^{-9}$ (sig) | $4.6 \times 10^{-8}$ (sig) | GWAS Catalog mapped gene |
| Hibar 2015 | Intracranial | 17q21.31 | rs17689882 | LINC02210-CRHR1 | 0 | absent (not in TWAS gene set) | absent (no expression model) | GWAS Catalog mapped gene |
| Hibar 2015 | Intracranial | 17q21.31 | rs17689882 | MAPT-IT1 | 66 | absent (no SNPs in gene window) | $8.7 \times 10^{-9}$ (sig) | TWAS-only gene within 1 Mb |
| Hibar 2015 | Intracranial | 17q21.31 | rs17689882 | LINC02210 | 174 | absent (no SNPs in gene window) | $1.3 \times 10^{-8}$ (sig) | TWAS-only gene within 1 Mb |
| Hibar 2015 | Intracranial | 17q21.31 | rs17689882 | KANSL1 | 200 | absent (no SNPs in gene window) | $7.5 \times 10^{-7}$ (sig) | TWAS-only gene within 1 Mb |
| Hibar 2015 | Intracranial | 17q21.31 | rs17689882 | MAPK8IP1P2 | 227 | absent (no SNPs in gene window) | $7.3 \times 10^{-9}$ (sig) | TWAS-only gene within 1 Mb |
| Hibar 2015 | Intracranial | 17q21.31 | rs17689882 | DND1P1 | 243 | absent (no SNPs in gene window) | $8.4 \times 10^{-9}$ (sig) | TWAS-only gene within 1 Mb |
| Hibar 2015 | Intracranial | 17q21.31 | rs17689882 | LRRC37A4P | 279 | absent (no SNPs in gene window) | $5.7 \times 10^{-9}$ (sig) | TWAS-only gene within 1 Mb |
| Hibar 2015 | Intracranial | 17q21.31 | rs17689882 | PLEKHM1 | 339 | $8.3 \times 10^{-6}$ | $2.0 \times 10^{-8}$ (sig) | TWAS-only gene within 1 Mb |
| Hibar 2015 | Intracranial | 17q21.31 | rs17689882 | KANSL1-AS1 | 364 | absent (no SNPs in gene window) | $1.0 \times 10^{-8}$ (sig) | TWAS-only gene within 1 Mb |
| Hibar 2015 | Intracranial | 17q21.31 | rs17689882 | ARHGAP27 | 395 | $1.4 \times 10^{-5}$ | $2.9 \times 10^{-8}$ (sig) | TWAS-only gene within 1 Mb |
| Hibar 2015 | Intracranial | 17q21.31 | rs17689882 | MAPK8IP1P1 | 414 | absent (no SNPs in gene window) | $2.8 \times 10^{-8}$ (sig) | TWAS-only gene within 1 Mb |
| Hibar 2015 | Intracranial | 17q21.31 | rs17689882 | RP11-259G18.3 | 430 | absent (no SNPs in gene window) | $2.8 \times 10^{-8}$ (sig) | TWAS-only gene within 1 Mb |
| Hibar 2015 | Intracranial | 17q21.31 | rs17689882 | RP11-259G18.1 | 438 | absent (no SNPs in gene window) | $9.2 \times 10^{-9}$ (sig) | TWAS-only gene within 1 Mb |
| Hibar 2015 | Intracranial | 17q21.31 | rs17689882 | LRRC37A | 463 | absent (no SNPs in gene window) | $5.6 \times 10^{-8}$ (sig) | TWAS-only gene within 1 Mb |
| Hibar 2015 | Intracranial | 17q21.31 | rs17689882 | LRRC37A2 | 682 | absent (no SNPs in gene window) | $4.6 \times 10^{-8}$ (sig) | TWAS-only gene within 1 Mb |

| Study | Trait | Locus | Lead variant | Gene | Gene to variant distance (kb) | MAGMA | TWAS | Relationship to GWAS locus |
|---|---|---|---|---|---|---|---|---|
| Hibar 2015 | Intracranial | 17q21.31 | rs17689882 | ARL17A | 687 | absent (no SNPs in gene window) | $2.3 \times 10^{-8}$ (sig) | TWAS-only gene within 1 Mb |
| Hibar 2015 | Intracranial | 17q21.31 | rs17689882 | FAM215B | 729 | absent (no SNPs in gene window) | $4.5 \times 10^{-9}$ (sig) | TWAS-only gene within 1 Mb |
| Hibar 2015 | Putamen | 14q22.3 | rs945270 | KTN1 | 32 | $2.2 \times 10^{-9}$ (sig) | $4.3 \times 10^{-8}$ (sig) | reported in Hibar 2015 + GWAS Catalog mapped gene |
| Hibar 2015 | Putamen | 14q22.3 | rs945270 | RPL13AP3 | 32 | absent (not in TWAS gene set) | absent (no expression model) | GWAS Catalog mapped gene |
| Hibar 2015 | Putamen | 14q22.3 | rs945270 | RP11-1012E15.2 | 163 | $9.3 \times 10^{-3}$ | $2.7 \times 10^{-6}$ (sig) | TWAS-only gene within 1 Mb |
| Hibar 2015 | Putamen | 18q21.2 | rs62097986 | DCC | 0 | $2.5 \times 10^{-10}$ (sig) | $4.8 \times 10^{-9}$ (sig) | reported in Hibar 2015 + GWAS Catalog mapped gene |
| Hibar 2015 | Putamen | 20q11.21 | rs6087771 | BCL2L1 | 0 | $5.7 \times 10^{-8}$ (sig) | absent (1 of 32 models, <4) | reported in Hibar 2015 + GWAS Catalog mapped gene |
| Hibar 2015 | Putamen | 11q14.1 | rs683250 | DLG2 | 0 | $4.0 \times 10^{-5}$ | $2.3 \times 10^{-5}$ | reported in Hibar 2015 + GWAS Catalog mapped gene |
| Smith 2021 | Amygdala | 1p32.3 | 1:51189909_CA_C | FAF1 | 0 | $1.7 \times 10^{-6}$ (sig) | absent (2 of 32 models, <4) | nearest gene (variant not in GWAS Catalog) |
| Smith 2021 | Amygdala | 1p32.3 | 1:51189909_CA_C | CDKN2C | 237 | $7.7 \times 10^{-5}$ | $4.4 \times 10^{-8}$ (sig) | TWAS-only gene within 1 Mb |
| Smith 2021 | Amygdala | 12p13.32 | rs11062908 | PARP11-AS1 | 0 | absent (not in TWAS gene set) | absent (no expression model) | GWAS Catalog mapped gene |
| Smith 2021 | Ant. cingulate | 6q22.32 | rs11759026 | CENPW | 122 | $6.0 \times 10^{-9}$ (sig) | $3.6 \times 10^{-7}$ (sig) | GWAS Catalog mapped gene |
| Smith 2021 | Ant. cingulate | 6q22.32 | rs11759026 | MIR588 | 14 | absent (not in TWAS gene set) | absent (no expression model) | GWAS Catalog mapped gene |
| Smith 2021 | Ant. cingulate | 5q23.3 | rs12187568 | ADAMTS19-AS1 | 61 | absent (not in TWAS gene set) | absent (no expression model) | GWAS Catalog mapped gene |
| Smith 2021 | Ant. cingulate | 12q14.3 | rs79487293 | MSRB3-AS1 | 0 | absent (not in TWAS gene set) | absent (no expression model) | GWAS Catalog mapped gene |
| Smith 2021 | Ant. cingulate | Xq13.1 | rs113774408 | NLGN3 | 0 | absent (not in TWAS gene set) | absent (no expression model) | GWAS Catalog mapped gene |
| Smith 2021 | Caudate | 1p36.32 | rs2817144 | PRDM16 | 0 | $1.8 \times 10^{-12}$ (sig) | absent (3 of 32 models, <4) | GWAS Catalog mapped gene |
| Smith 2021 | Caudate | 3p12.3 | rs66945110 | ROBO1 | 0 | $1.8 \times 10^{-8}$ (sig) | $2.9 \times 10^{-2}$ | nearest gene (variant not in GWAS Catalog) |
| Smith 2021 | Caudate | 5q11.2 | rs4865515 | ISL1 | 205 | absent (not in TWAS gene set) | absent (no expression model) | nearest gene (variant not in GWAS Catalog) |
| Smith 2021 | Caudate | 9q33.3 | rs7040561 | PBX3 | 0 | $6.2 \times 10^{-5}$ | $5.6 \times 10^{-1}$ | GWAS Catalog mapped gene |
| Smith 2021 | Caudate | 11q14.3 | rs2845880 | FAT3 | 68 | $7.9 \times 10^{-8}$ (sig) | absent (1 of 32 models, <4) | GWAS Catalog mapped gene |
| Smith 2021 | Caudate | 14q13.1 | rs8005244 | CFL2 | 10 | $2.7 \times 10^{-6}$ | $1.6 \times 10^{-4}$ | nearest gene (variant not in GWAS Catalog) |
| Smith 2021 | Caudate | 16q24.2 | rs35555768 | C16orf95 | 0 | $4.1 \times 10^{-7}$ (sig) | absent (2 of 32 models, <4) | nearest gene (variant not in GWAS Catalog) |
| Smith 2021 | Caudate | 17p13.2 | rs111959731 | UBE2G1 | 0 | $1.0 \times 10^{-4}$ | absent (1 of 32 models, <4) | nearest gene (variant not in GWAS Catalog) |
| Smith 2021 | Caudate | 18q11.2 | rs62082217 | ZNF521 | 0 | $1.2 \times 10^{-2}$ | absent (2 of 32 models, <4) | nearest gene (variant not in GWAS Catalog) |
| Smith 2021 | Caudate | 20q11.21 | rs192009275 | BCL2L1 | 1 | $5.7 \times 10^{-10}$ (sig) | absent (1 of 32 models, <4) | GWAS Catalog mapped gene |
| Smith 2021 | Caudate | 20q11.21 | rs192009275 | COX4I2 | 18 | $7.6 \times 10^{-5}$ | $2.1 \times 10^{-6}$ (sig) | GWAS Catalog mapped gene |

| Study | Trait | Locus | Lead variant | Gene | Gene to variant distance (kb) | MAGMA | TWAS | Relationship to GWAS locus |
| --- | --- | --- | --- | --- | --- | --- | --- | --- |
| Smith 2021 | Caudate | 20q11.21 | rs192009275 | DUSP15 | 184 | $4.3 \times 10^{-5}$ | $1.7 \times 10^{-6}$ (sig) | TWAS-only gene within 1 Mb |
| Smith 2021 | Caudate | 21q22.2 | rs9975452 | DSCAM | 0 | $1.9 \times 10^{-10}$ (sig) | absent (3 of 32 models, <4) | nearest gene (variant not in GWAS Catalog) |
| Smith 2021 | Cerebellar hemi. | 1p32.3 | 1:51646056_CTTTTTTTTTT_C | C1orf185 | 32 | absent (not in TWAS gene set) | absent (no expression model) | nearest gene (variant not in GWAS Catalog) |
| Smith 2021 | Cerebellar hemi. | 1q25.2 | rs2294654 | SRGAP2D | 0 | $4.2 \times 10^{-2}$ | absent (1 of 32 models, <4) | nearest gene (variant not in GWAS Catalog) |
| Smith 2021 | Cerebellar hemi. | 1q25.2 | rs2294654 | PAPPA2 | 0 | $1.8 \times 10^{-9}$ (sig) | $6.4 \times 10^{-5}$ | nearest gene (variant not in GWAS Catalog) |
| Smith 2021 | Cerebellar hemi. | 2q36.1 | rs2234675 | PAX3 | 0 | absent (not in TWAS gene set) | absent (no expression model) | GWAS Catalog mapped gene |
| Smith 2021 | Cerebellar hemi. | 4p16.2 | rs2172442 | STX18-AS1 | 50 | $8.3 \times 10^{-2}$ | $9.7 \times 10^{-1}$ | GWAS Catalog mapped gene |
| Smith 2021 | Cerebellar hemi. | 4q24 | rs13105682 | BANK1 | 0 | $4.0 \times 10^{-7}$ (sig) | $6.9 \times 10^{-5}$ | GWAS Catalog mapped gene |
| Smith 2021 | Cerebellar hemi. | 4q24 | rs13135092 | SLC39A8 | 0 | $2.2 \times 10^{-7}$ (sig) | $2.7 \times 10^{-3}$ | GWAS Catalog mapped gene |
| Smith 2021 | Cerebellar hemi. | 6q16.2 | rs7774658 | FAXC | 0 | $8.0 \times 10^{-9}$ (sig) | $8.8 \times 10^{-7}$ (sig) | nearest gene (variant not in GWAS Catalog) |
| Smith 2021 | Cerebellar hemi. | 6q22.32 | 6:126744993_AATT_A | CENPW | 75 | $1.2 \times 10^{-7}$ (sig) | $8.4 \times 10^{-10}$ (sig) | nearest gene (variant not in GWAS Catalog) |
| Smith 2021 | Cerebellar hemi. | 7q36.3 | rs10214998 | RNF32-DT | 181 | $1.0 \times 10^{-4}$ | $9.3 \times 10^{-1}$ | GWAS Catalog mapped gene |
| Smith 2021 | Cerebellar hemi. | 7q36.3 | rs374680352 | RNF32-DT | 18 | $1.0 \times 10^{-4}$ | $9.3 \times 10^{-1}$ | GWAS Catalog mapped gene |
| Smith 2021 | Cerebellar hemi. | 8q24.3 | rs13268108 | DENND3 | 88 | $2.8 \times 10^{-1}$ | absent (3 of 32 models, <4) | GWAS Catalog mapped gene |
| Smith 2021 | Cerebellar hemi. | 8q24.3 | rs13268108 | PTK2 | 27 | $3.6 \times 10^{-2}$ | $2.7 \times 10^{-4}$ | GWAS Catalog mapped gene |
| Smith 2021 | Cerebellar hemi. | 9q33.1 | rs72754248 | PAPPA | 0 | absent (not in TWAS gene set) | absent (no expression model) | GWAS Catalog mapped gene |
| Smith 2021 | Cerebellar hemi. | 9q33.1 | rs71502077 | ASTN2 | 0 | $9.9 \times 10^{-7}$ (sig) | $8.5 \times 10^{-1}$ | GWAS Catalog mapped gene |
| Smith 2021 | Cerebellar hemi. | 11q12.2 | rs4246215 | FADS2 | 0 | $5.7 \times 10^{-12}$ (sig) | absent (1 of 32 models, <4) | GWAS Catalog mapped gene |
| Smith 2021 | Cerebellar hemi. | 11q12.2 | rs4246215 | FEN1 | 0 | $1.4 \times 10^{-8}$ (sig) | absent (2 of 32 models, <4) | GWAS Catalog mapped gene |
| Smith 2021 | Cerebellar hemi. | 11q12.2 | rs4246215 | FADS3 | 77 | $2.4 \times 10^{-5}$ | $1.0 \times 10^{-8}$ (sig) | TWAS-only gene within 1 Mb |
| Smith 2021 | Cerebellar hemi. | 12q23.2 | rs35872193 | WASHC3 | 0 | $2.0 \times 10^{-13}$ (sig) | $2.8 \times 10^{-9}$ (sig) | GWAS Catalog mapped gene |
| Smith 2021 | Cerebellar hemi. | 15q26.3 | rs6598536 | IGF1R | 31 | $4.8 \times 10^{-2}$ | $8.3 \times 10^{-1}$ | nearest gene (variant not in GWAS Catalog) |
| Smith 2021 | DLPFC | 6q22.32 | rs853974 | RSPO3 | 371 | $1.1 \times 10^{-2}$ | $5.3 \times 10^{-4}$ | GWAS Catalog mapped gene |
| Smith 2021 | DLPFC | 6q22.32 | rs853974 | RPS4XP9 | 64 | absent (not in TWAS gene set) | absent (no expression model) | GWAS Catalog mapped gene |
| Smith 2021 | DLPFC | 6q22.32 | rs853974 | CENPW | 399 | $3.5 \times 10^{-6}$ | $3.0 \times 10^{-6}$ (sig) | TWAS-only gene within 1 Mb |

| Study | Trait | Locus | Lead variant | Gene | Gene to variant distance (kb) | MAGMA | TWAS | Relationship to GWAS locus |
|---|---|---|---|---|---|---|---|---|
| Smith 2021 | DLPFC | 11p11.2 | rs66716358 | ALX4 | 0 | $1.4 \times 10^{-9}$ (sig) | $1.6 \times 10^{-9}$ (sig) | GWAS Catalog mapped gene |
| Smith 2021 | DLPFC | 7p14.1 | rs10264709 | MRPL32 | 39 | $9.9 \times 10^{-6}$ | $1.5 \times 10^{-2}$ | GWAS Catalog mapped gene |
| Smith 2021 | DLPFC | 11p14.1 | 11:27603644_TA_T | BDNF-AS | 0 | $2.1 \times 10^{-8}$ (sig) | $7.6 \times 10^{-8}$ (sig) | nearest gene (variant not in GWAS Catalog) |
| Smith 2021 | DLPFC | 11p14.1 | 11:27603644_TA_T | LIN7C | 75 | $3.9 \times 10^{-6}$ | $1.1 \times 10^{-6}$ (sig) | TWAS-only gene within 1 Mb |
| Smith 2021 | DLPFC | 12q21.2 | rs4842266 | NOP56P3 | 1 | absent (not in TWAS gene set) | absent (no expression model) | GWAS Catalog mapped gene |
| Smith 2021 | DLPFC | 12q21.2 | rs4842266 | SYT1-AS1 | 54 | absent (not in TWAS gene set) | absent (no expression model) | GWAS Catalog mapped gene |
| Smith 2021 | DLPFC | Xq26.3 | rs12843772 | ZIC3 | 0 | absent (not in TWAS gene set) | absent (no expression model) | GWAS Catalog mapped gene |
| Smith 2021 | DLPFC | Xq26.3 | rs12843772 | LINC02931 | 2 | absent (not in TWAS gene set) | absent (no expression model) | GWAS Catalog mapped gene |
| Smith 2021 | Hippocampus | 1p32.3 | rs6699195 | SSBP3 | 0 | $1.3 \times 10^{-12}$ (sig) | absent (1 of 32 models, <4) | GWAS Catalog mapped gene |
| Smith 2021 | Hippocampus | 2q24.2 | rs2909457 | DPP4 | 3 | $6.9 \times 10^{-11}$ (sig) | absent (3 of 32 models, <4) | GWAS Catalog mapped gene |
| Smith 2021 | Hippocampus | 2q24.2 | rs2909457 | SLC4A10 | 4 | $7.0 \times 10^{-5}$ | absent (2 of 32 models, <4) | GWAS Catalog mapped gene |
| Smith 2021 | Hippocampus | 6q25.1 | 6:150020194_CA_C | LATS1 | 0 | $5.0 \times 10^{-10}$ (sig) | $3.8 \times 10^{-11}$ (sig) | nearest gene (variant not in GWAS Catalog) |
| Smith 2021 | Hippocampus | 9q33.1 | rs7030607 | ASTN2 | 0 | $3.9 \times 10^{-8}$ (sig) | $5.2 \times 10^{-1}$ | GWAS Catalog mapped gene |
| Smith 2021 | Hippocampus | 10q26.13 | rs2280450 | FAM53B | 3 | $4.5 \times 10^{-13}$ (sig) | $1.2 \times 10^{-7}$ (sig) | GWAS Catalog mapped gene |
| Smith 2021 | Hippocampus | 10q26.13 | rs2280450 | EEF1AKMT2 | 0 | $2.8 \times 10^{-14}$ (sig) | $1.1 \times 10^{-16}$ (sig) | GWAS Catalog mapped gene |
| Smith 2021 | Hippocampus | 10q26.13 | rs2280450 | LHPP | 130 | $2.9 \times 10^{-6}$ | $2.1 \times 10^{-6}$ (sig) | TWAS-only gene within 1 Mb |
| Smith 2021 | Hippocampus | 12q14.3 | rs17178006 | MSRB3 | 0 | $3.1 \times 10^{-18}$ (sig) | $6.7 \times 10^{-14}$ (sig) | GWAS Catalog mapped gene |
| Smith 2021 | Hippocampus | 12q24.22 | rs146607495 | HRK | 0 | absent (not in TWAS gene set) | absent (no expression model) | GWAS Catalog mapped gene |
| Smith 2021 | Hippocampus | 15q26.2 | rs8043491 | ARRDC4 | 69 | $7.0 \times 10^{-1}$ | absent (2 of 32 models, <4) | GWAS Catalog mapped gene |
| Smith 2021 | Hippocampus | 15q26.2 | rs8043491 | LINC00923 | 17 | absent (not in TWAS gene set) | absent (no expression model) | GWAS Catalog mapped gene |
| Smith 2021 | Nuc. accumbens | 4p14 | rs201791735 | KLF3-AS1 | 0 | $9.5 \times 10^{-9}$ (sig) | $8.9 \times 10^{-6}$ | GWAS Catalog mapped gene |
| Smith 2021 | Nuc. accumbens | 4q24 | rs17199964 | BANK1 | 0 | $4.1 \times 10^{-4}$ | $3.7 \times 10^{-4}$ | GWAS Catalog mapped gene |
| Smith 2021 | Nuc. accumbens | 4q24 | rs13135092 | SLC39A8 | 0 | $5.2 \times 10^{-10}$ (sig) | $3.2 \times 10^{-2}$ | GWAS Catalog mapped gene |
| Smith 2021 | Nuc. accumbens | 12q13.13 | rs533228352 | ATF7 | 0 | $1.6 \times 10^{-6}$ (sig) | absent (1 of 32 models, <4) | nearest gene (variant not in GWAS Catalog) |
| Smith 2021 | Nuc. accumbens | 12q13.13 | rs533228352 | ATP5MC2 | 55 | $2.7 \times 10^{-5}$ | $4.0 \times 10^{-7}$ (sig) | TWAS-only gene within 1 Mb |

| Study | Trait | Locus | Lead variant | Gene | Gene to variant distance (kb) | MAGMA | TWAS | Relationship to GWAS locus |
|---|---|---|---|---|---|---|---|---|
| Smith 2021 | Putamen | 1p13.1 | rs530315410 | PTGFRN | 0 | $1.0 \times 10^{-8}$ (sig) | $3.4 \times 10^{-3}$ | nearest gene (variant not in GWAS Catalog) |
| Smith 2021 | Putamen | 4p14 | rs2242189 | KLF3 | 0 | $3.6 \times 10^{-9}$ (sig) | absent (2 of 32 models, <4) | GWAS Catalog mapped gene |
| Smith 2021 | Putamen | 6p22.2 | rs198818 | H2AC6 | 0 | $6.6 \times 10^{-9}$ (sig) | $1.9 \times 10^{-3}$ | GWAS Catalog mapped gene |
| Smith 2021 | Putamen | 6p22.2 | rs198818 | BTN2A2 | 258 | $2.0 \times 10^{-4}$ | $3.6 \times 10^{-8}$ (sig) | TWAS-only gene within 1 Mb |
| Smith 2021 | Putamen | 6p22.2 | rs198818 | BTN3A1 | 277 | $2.8 \times 10^{-4}$ | $3.1 \times 10^{-9}$ (sig) | TWAS-only gene within 1 Mb |
| Smith 2021 | Putamen | 6p22.2 | rs198818 | BTN3A3 | 315 | $6.3 \times 10^{-3}$ | $1.3 \times 10^{-8}$ (sig) | TWAS-only gene within 1 Mb |
| Smith 2021 | Putamen | 6p21.33 | rs9265751 | HLA-B | 0 | $1.5 \times 10^{-13}$ (sig) | $7.0 \times 10^{-6}$ | nearest gene (variant not in GWAS Catalog) |
| Smith 2021 | Putamen | 6p21.33 | rs9265751 | HCG27 | 132 | $4.8 \times 10^{-6}$ | $7.4 \times 10^{-8}$ (sig) | TWAS-only gene within 1 Mb |
| Smith 2021 | Putamen | 6p21.33 | rs9265751 | DDX39B | 194 | $2.5 \times 10^{-5}$ | $2.6 \times 10^{-6}$ (sig) | TWAS-only gene within 1 Mb |
| Smith 2021 | Putamen | 6p21.33 | rs9265751 | ATP6V1G2 | 208 | $2.1 \times 10^{-4}$ | $2.3 \times 10^{-8}$ (sig) | TWAS-only gene within 1 Mb |
| Smith 2021 | Putamen | 6p21.33 | rs9265751 | HSPA1L | 474 | $1.1 \times 10^{-3}$ | $2.4 \times 10^{-8}$ (sig) | TWAS-only gene within 1 Mb |
| Smith 2021 | Putamen | 6p21.1 | rs2790102 | RUNX2 | 0 | $1.3 \times 10^{-9}$ (sig) | $1.0 \times 10^{-12}$ (sig) | GWAS Catalog mapped gene |
| Smith 2021 | Putamen | 10q25.3 | rs72833408 | SHTN1 | 0 | $6.6 \times 10^{-8}$ (sig) | absent (2 of 32 models, <4) | GWAS Catalog mapped gene |
| Smith 2021 | Putamen | 11q14.1 | rs7928920 | DLG2 | 0 | $7.8 \times 10^{-8}$ (sig) | $4.6 \times 10^{-9}$ (sig) | nearest gene (variant not in GWAS Catalog) |
| Smith 2021 | Putamen | 11q23.3 | rs688968 | DSCAML1 | 0 | $1.1 \times 10^{-9}$ (sig) | absent (1 of 32 models, <4) | GWAS Catalog mapped gene |
| Smith 2021 | Putamen | 14q22.3 | rs945270 | RPL13AP3 | 32 | absent (not in TWAS gene set) | absent (no expression model) | GWAS Catalog mapped gene |
| Smith 2021 | Putamen | 14q22.3 | rs945270 | KTN1 | 32 | $1.1 \times 10^{-12}$ (sig) | $5.8 \times 10^{-13}$ (sig) | GWAS Catalog mapped gene |
| Smith 2021 | Putamen | 18q21.2 | rs375051009 | DCC | 0 | $7.8 \times 10^{-25}$ (sig) | $9.7 \times 10^{-14}$ (sig) | GWAS Catalog mapped gene |
| Smith 2021 | Putamen | 20q11.21 | rs6121243 | MYLK2 | 0 | $7.0 \times 10^{-13}$ (sig) | $1.3 \times 10^{-15}$ (sig) | GWAS Catalog mapped gene |
