## Supplementary Table 2 for "Associating estimated gene expression with neuroimaging phenotypes across people and brain regions with AGENT-P"

**Supplementary Table 2.** Genes identified only by meta-analysis TWAS near variants reported in other GWAS of the same brain structure. Each gene was Bonferroni-significant in meta-analysis TWAS but not in MAGMA. Each also lay more than 1 Mb from any variant reported by the source GWAS (Hibar et al. or Smith et al.), and within 500 kb of a genome-wide significant variant (p≤5×10^(-8)) reported for the same brain structure in another GWAS. The TWAS and MAGMA columns give each gene’s p-value from the two analyses, and “(sig)” marks Bonferroni significance (p_"Bonferroni" <0.05). The Hit columns describe the nearest of these variants: the GWAS trait, the variant ID, its distance from the TWAS-only gene, its p-value, its mapped gene, and the study and PubMed ID that reported it.

| Study | Trait | Locus | Gene | TWAS | MAGMA | Hit trait | Hit variant | Hit distance (kb) | Hit p-value | Hit mapped gene | Hit study | Hit PMID |
|---|---|---|---|---|---|---|---|---|---|---|---|---|
| Smith 2021 | Amygdala | 20q11.22 | GDF5 | $1.4 \times 10^{-6}$ (sig) | $1.5 \times 10^{-3}$ | Mean volume of bilateral amygdala | rs35724563 | 26 | $1.0 \times 10^{-9}$ | UQCC1 | Ji Y 2025 | 40097784 |
| Smith 2021 | Amygdala | 20q11.22 | NFS1 | $2.5 \times 10^{-6}$ (sig) | $1.1 \times 10^{-3}$ | Mean volume of bilateral amygdala | rs35724563 | 261 | $1.0 \times 10^{-9}$ | UQCC1 | Ji Y 2025 | 40097784 |
| Smith 2021 | Caudate | 7q22.1 | TFR2 | $1.5 \times 10^{-9}$ (sig) | $2.4 \times 10^{-2}$ | Caudate nucleus volume | rs35305377 | 279 | $1.0 \times 10^{-8}$ | STAG3L5P-PVRIG2P-PILRB | Satizabal CL 2019 | 31636452 |
| Smith 2021 | Caudate | 7q22.1 | AP4M1 | $2.9 \times 10^{-6}$ (sig) | $5.0 \times 10^{-2}$ | Caudate nucleus volume | rs35305377 | 231 | $1.0 \times 10^{-8}$ | STAG3L5P-PVRIG2P-PILRB | Satizabal CL 2019 | 31636452 |
| Smith 2021 | Cerebellar hemi. | 1p31.1 | ACADM | $1.6 \times 10^{-6}$ (sig) | $3.8 \times 10^{-2}$ | Cerebellar grey matter morphology (MOSTest) | rs76934732 | 177 | $2.0 \times 10^{-64}$ | SLC44A5 | Moberget T 2026 | 41703085 |
| Smith 2021 | Cerebellar hemi. | 8p23.1 | SLC35G5 | $3.2 \times 10^{-6}$ (sig) | $2.6 \times 10^{-5}$ | Total cerebellar volume (excluding Crus I vermis) | rs2572397 | 12 | $3.0 \times 10^{-9}$ | MTMR9 | Chambers T 2022 | 35079123 |
| Smith 2021 | Cerebellar hemi. | 15q25.2 | GOLGA6L9 | $4.8 \times 10^{-7}$ (sig) | $5.4 \times 10^{-2}$ | Total cerebellar volume (excluding Crus I vermis) | rs62012045 | 201 | $1.0 \times 10^{-8}$ | EFL1 | Chambers T 2022 | 35079123 |
| Smith 2021 | Cerebellar hemi. | 15q25.2 | ADAMTS7P1 | $4.6 \times 10^{-8}$ (sig) | $5.5 \times 10^{-5}$ | Total cerebellar volume (excluding Crus I vermis) | rs62012045 | 69 | $1.0 \times 10^{-8}$ | EFL1 | Chambers T 2022 | 35079123 |
| Smith 2021 | Cerebellar hemi. | 15q25.2 | GOLGA6L10 | $1.6 \times 10^{-8}$ (sig) | $9.2 \times 10^{-6}$ | Total cerebellar volume (excluding Crus I vermis) | rs62012045 | 111 | $1.0 \times 10^{-8}$ | EFL1 | Chambers T 2022 | 35079123 |
| Smith 2021 | Cerebellar hemi. | 8p23.1 | AF131216.7 | $2.0 \times 10^{-6}$ (sig) | $4.4 \times 10^{-6}$ | Total cerebellar volume (excluding Crus I vermis) | rs2572397 | 34 | $3.0 \times 10^{-9}$ | MTMR9 | Chambers T 2022 | 35079123 |
| Smith 2021 | DLPFC | 19q13.12 | ZBTB32 | $6.7 \times 10^{-7}$ (sig) | $3.2 \times 10^{-4}$ | Regional cortical thickness (rostral middle frontal) | rs11302520 | 12 | $5.0 \times 10^{-9}$ | TYMSP2 - ZBTB32 | Zhukovsky P 2024 | 38890310 |
| Smith 2021 | DLPFC | 19q13.12 | UPK1A | $3.5 \times 10^{-7}$ (sig) | $5.9 \times 10^{-4}$ | Regional cortical thickness (rostral middle frontal) | rs11302520 | 14 | $5.0 \times 10^{-9}$ | TYMSP2 - ZBTB32 | Zhukovsky P 2024 | 38890310 |
| Smith 2021 | DLPFC | 19q13.12 | COX6B1 | $5.7 \times 10^{-7}$ (sig) | $1.7 \times 10^{-3}$ | Regional cortical thickness (rostral middle frontal) | rs11302520 | 34 | $5.0 \times 10^{-9}$ | TYMSP2 - ZBTB32 | Zhukovsky P 2024 | 38890310 |
| Smith 2021 | DLPFC | 19q13.12 | AC002398.13 | $9.7 \times 10^{-7}$ (sig) | $4.6 \times 10^{-3}$ | Regional cortical thickness (rostral middle frontal) | rs11302520 | 78 | $5.0 \times 10^{-9}$ | TYMSP2 - ZBTB32 | Zhukovsky P 2024 | 38890310 |
| Smith 2021 | DLPFC | 19q13.12 | KMT2B | $1.4 \times 10^{-6}$ (sig) | $7.3 \times 10^{-5}$ | Regional cortical thickness (rostral middle frontal) | rs11302520 | 25 | $5.0 \times 10^{-9}$ | TYMSP2 - ZBTB32 | Zhukovsky P 2024 | 38890310 |
| Smith 2021 | Hippocampus | 5q14.2-q14.3 | VCAN | $4.8 \times 10^{-9}$ (sig) | $3.8 \times 10^{-6}$ | Right hippocampal volume | rs3852188 | 0 | $5.0 \times 10^{-13}$ | VCAN, VCAN-AS1 | Liu N 2023 | 37337106 |
| Smith 2021 | Hippocampus | 11q23.3 | DDX6 | $1.1 \times 10^{-6}$ (sig) | $6.7 \times 10^{-5}$ | Left hippocampal volume (tail) | rs12223220 | 31 | $2.0 \times 10^{-9}$ | RNU6-376P - DDX6 | Liu N 2023 | 37337106 |
| Smith 2021 | Hippocampus | 16p11.2 | BOLA2 | $1.6 \times 10^{-6}$ (sig) | $6.9 \times 10^{-1}$ | Hippocampal right GC-ML-DG volume (head) | rs3924855 | 489 | $5.0 \times 10^{-9}$ | TMEM219 | Liu N 2023 | 37337106 |
| Smith 2021 | Hippocampus | 16p11.2 | NPIPB13 | $8.8 \times 10^{-7}$ (sig) | $1.9 \times 10^{-1}$ | Right hippocampal volume | rs7542 | 108 | $2.0 \times 10^{-11}$ | MAPK3 | Liu N 2023 | 37337106 |
| Smith 2021 | Hippocampus | 16p11.2 | RP11-455F5.6 | $9.2 \times 10^{-7}$ (sig) | $1.2 \times 10^{-4}$ | Right hippocampal volume | rs7542 | 3 | $2.0 \times 10^{-11}$ | MAPK3 | Liu N 2023 | 37337106 |
